# The C9orf72-SMCR8 complex acts as a RAB5 GAP to coordinate endosomal maturation and restrain small extracellular vesicle release

**DOI:** 10.64898/2026.12.08.771807

**Authors:** Qirui Zhao, Shanshan Jiang, Zehui Li, Yuqi Yin, Mengdaijia Zhou, Yuran Zeng, Mei Yang, Yonghua Wang

**Affiliations:** Yunnan Key Laboratory of Cell Metabolism and Diseases, School of Life Sciences, Yunnan University, Kunming, China

**Keywords:** C9orf72, SMCR8, RAB5, endosomal maturation, multivesicular bodies, small extracellular vesicles, microglia, ALS/FTD

## Abstract

Hexanucleotide repeat expansions in C9orf72 are the most common genetic cause of amyotrophic lateral sclerosis (ALS) and frontotemporal dementia (FTD), yet the physiological functions of C9orf72 in the endolysosomal system remain incompletely understood. Here, we identify the C9orf72-SMCR8 complex as a GTPase-activating protein (GAP) for RAB5 that couples early endosomal maturation to multivesicular body fate and small extracellular vesicle (sEV) release.

Loss of C9orf72 or SMCR8 increases sEV-associated protein output across multiple cell types, and C9orf72-knockout mice show elevated circulating sEV-associated proteins. In C9orf72-deficient cells, CD63-positive compartments redistribute toward the cell periphery and undergo more frequent exocytic events, while increased sEV output depends on RAB27A. C9orf72 deficiency is associated with increased RAB5 effector engagement, enlarged endosomal compartments, delayed RAB5-to-RAB7 conversion, and impaired cargo progression to LAMP1-positive compartments. The C9orf72-SMCR8 complex associates with RAB5 and stimulates its GTP hydrolysis in vitro, whereas the C9orf72 W33A substitution reduces RAB5 binding and GAP activity. Expression of dominant-negative RAB5 suppressed the elevated sEV-associated marker output, whereas the C9orf72(W33A) mutant exhibited limited phenotypic correction. Microglial sEV preparations also show an altered molecular profile, with increased abundance of TNF-α, IL-1β, CD86, and miR-155-5p. Together, these findings support a C9orf72-SMCR8-RAB5 axis linking endosomal maturation to multivesicular body fate and sEV release, with potential implications for inflammatory communication in C9orf72-associated ALS/FTD.

## Introduction

Amyotrophic lateral sclerosis (ALS) and frontotemporal dementia (FTD) are clinically and neuropathologically related neurodegenerative disorders characterized by progressive neuronal dysfunction, neuroinflammation, and cell loss(Balendra & Isaacs, 2018; Beckers et al., 2021; Dobson-Stone et al., 2012; Sha et al., 2012; Yang et al., 2025). A GGGGCC hexanucleotide repeat expansion in C9orf72 is the most common genetic cause of both diseases(Smeyers et al., 2021).

Repeat-containing RNAs and dipeptide repeat proteins generated by repeat-associated non-AUG translation contribute to disease-associated toxicity(Balendra & Isaacs, 2018; DeJesus-Hernandez et al., 2011). In parallel, reduced C9orf72 transcript and protein abundance have been implicated in disease pathogenesis, suggesting that loss of normal C9orf72 function may contribute to the consequences of the repeat expansion(DeJesus-Hernandez et al., 2011; Gitler & Tsuiji, 2016; Liu et al., 2023; Shao et al., 2019; Zhu et al., 2020).

C9orf72 forms a stable heterotrimeric complex with SMCR8 and WDR41 that regulates autophagy, membrane trafficking, lysosomal homeostasis, and innate immune signaling(Amick et al., 2016; Blokhuis et al., 2016; Sellier et al., 2016; Shao et al., 2020; Shi et al., 2018; Su et al., 2020; Sullivan et al., 2016; Ugolino et al., 2016; Yang et al., 2016; Zhang et al., 2025). Structural and biochemical studies have identified GAP activity of the C9orf72-SMCR8 complex toward selected ARF and RAB family GTPases, including ARF1(Su et al., 2021; Su et al., 2020), RAB8A(Li et al., 2026; Tang et al., 2023), and RAB11A(Tang, Sheng, Xu, Zhan, et al., 2020).

Biochemical activity toward RAB5A has also been reported(Farg et al., 2014; Iyer et al., 2018; Shi et al., 2018), but its functional significance for endosomal maturation and sEV release remains unclear. In myeloid cells, disruption of the complex perturbs STING-type I interferon and mTORC1-AKT signaling and promotes inflammatory microglial states(Lan et al., 2019; McAlpine et al., 2018; McCauley et al., 2020; O’Rourke et al., 2016; Pang & Hu, 2023; Vahsen et al., 2023). Previous work, including our own, has shown that C9orf72-SMCR8-dependent regulation of RAB8A supports ESCRT-mediated lysosomal membrane repair(Li et al., 2026).

Loss of this activity compromises lysosomal integrity and contributes to age-dependent neuroinflammation(Herbst et al., 2020; Lall et al., 2021). These findings establish a role for the complex in endolysosomal homeostasis but leave its contribution to earlier steps of the endocytic pathway unresolved.

The transition from RAB5-positive early endosomes to RAB7-positive late endosomes is a critical checkpoint in endosomal maturation(Rink et al., 2005). This transition requires timely termination of RAB5 signaling, acquisition of RAB7-associated membrane identity, and coordinated remodeling of membrane domains and effectors(Chotard et al., 2010; Hiragi et al., 2022; Nordmann et al., 2010). Persistent RAB5 activity can produce enlarged compartments with overlapping early- and late-endosomal features(Rink et al., 2005; Wegener et al., 2010), delay cargo delivery to lysosomes(Hiragi et al., 2022; Shao et al., 2025), and potentially alter the fate of multivesicular bodies (MVBs)(Trajkovic et al., 2008). MVBs can fuse with lysosomes for cargo degradation or with the plasma membrane to release intraluminal vesicles as extracellular vesicles(Arya et al., 2024; Shelke et al., 2023). Organelle positioning and exocytic competence are influenced by mechanisms including ARL8-dependent outward transport of late endocytic compartments and RAB27A-dependent docking at the plasma membrane(Rosa-Ferreira & Munro, 2011; Verweij et al., 2022).

sEVs can mediate intercellular communication within the central nervous system by transferring proteins, lipids, and RNAs between neural and glial cells(Ahmad et al., 2022; Budnik et al., 2016; Jucker & Walker, 2013; Kalluri & LeBleu, 2020; Marangon et al., 2023; Mushtaq et al., 2025). Microglial sEV preparations can contain cytokines, membrane proteins, and microRNAs that reflect the activation state of the donor cells(Gabrielli et al., 2022; Santiago et al., 2023). Endosomal trafficking defects in microglia may therefore affect extracellular communication by changing both vesicle output and the abundance of vesicle-associated molecules. Whether C9orf72-SMCR8-dependent RAB5 regulation contributes to the RAB5-to-RAB7 transition and the balance between degradative and secretory MVB trafficking remains unresolved.

Here, we investigate the cellular and physiological function of the RAB5 GAP activity of the C9orf72-SMCR8 complex. Loss of C9orf72 or SMCR8 increases sEV-associated protein output across multiple cell types and disrupts endosomal organization. Mechanistic analyses in C9orf72-deficient cells reveal increased RAB5-EEA1 association, enlarged endosomes, prolonged RAB5 retention during endosomal maturation, delayed cargo progression, and reduced overlap between CD63-positive and LAMP1-positive compartments. These defects are accompanied by peripheral redistribution of CD63-positive compartments, increased exocytic-event frequency, and RAB27A-dependent elevation of sEV output. In microglia, sEV preparations show an altered cargo profile enriched in TNF-α, IL-1β, CD86, and miR-155-5p. Together, these findings define a C9orf72-SMCR8-RAB5 axis that couples endosomal maturation to MVB fate and constrains sEV release, and show that its disruption in microglia reshapes the inflammatory cargo of microglial sEVs.

## Results

### Loss of C9orf72 or SMCR8 increases extracellular vesicle release across multiple cell types and in mouse plasma

To determine whether C9orf72 regulates the output of circulating sEVs, we isolated sEVs by differential ultracentrifugation from equal volumes of plasma pooled from age- and sex-matched C9orf72-knockout (C9orf72 KO) mice and wild-type (WT) littermates. Immunoblotting of equal-volume sEV preparations revealed increased abundance of the sEV-associated markers ALIX and TSG101 and the tetraspanins CD9, CD63, and CD81 in C9orf72 KO plasma preparations (Fig. 1A, B). Because C9orf72 KO mice display a systemic inflammatory phenotype and microglia are central mediators of neuroinflammation, we next asked whether microglial sEV release is similarly altered. Primary microglia isolated in parallel from littermate WT and C9orf72 KO neonates showed a comparable increase in sEV-enriched markers in preparations from conditioned medium, while the endoplasmic reticulum marker calnexin was below the detection limit in the sEV fractions, consistent with minimal intracellular contamination (Fig. 1C, D).

**Figure 1.**
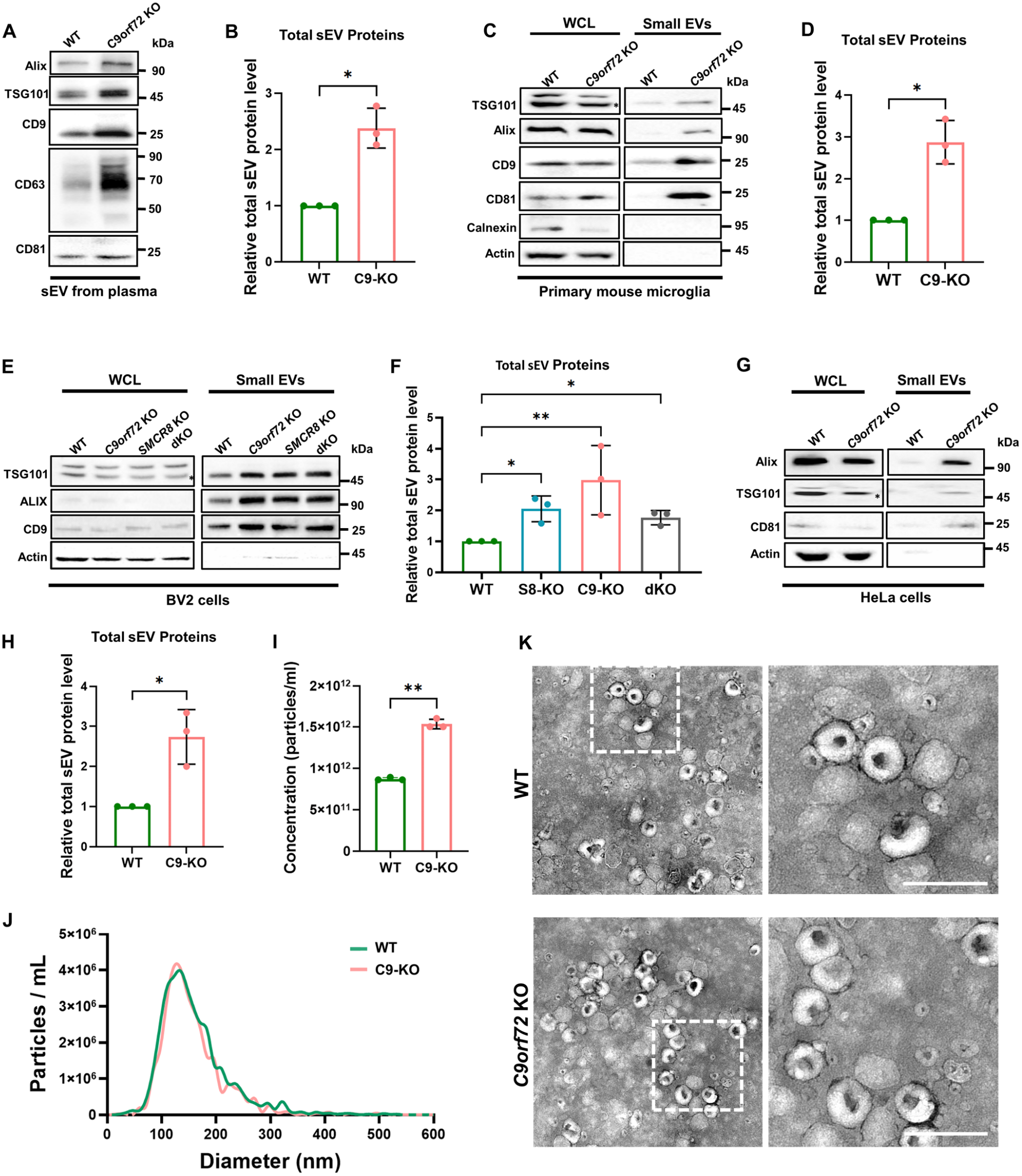
Loss of C9orf72 and/or SMCR8 increases small extracellular vesicle release in mouse plasma and across multiple cell types. (A) Immunoblot analysis of ALIX, TSG101, CD9, CD63, and CD81 in sEV preparations isolated by differential ultracentrifugation from equal volumes of plasma pooled from 3-month-old WT and C9orf72 KO mice. Five mice pooled per preparation, age- and sex-matched littermates processed in parallel. (B) Quantification of sEV-associated marker levels in (A), expressed as fold change relative to WT, which was set to 1. n = 3 independent experiments. (C) Immunoblot analysis of ALIX, TSG101, CD9, CD81, and the endoplasmic reticulum marker calnexin in whole-cell lysates (WCLs) and sEV preparations from conditioned medium of WT and C9orf72 KO primary mouse microglia isolated from postnatal day 0 (P0) littermate pups. β-actin served as the WCL loading control. Calnexin signal was robust in WCLs and below the detection limit in sEV fractions, confirming minimal intracellular contamination. (D) Quantification of sEV-associated marker levels in(C), normalized to β-actin in the corresponding WCLs and expressed as fold change relative to WT, which was set to 1. n = 3 independent experiments. (E) Immunoblot analysis of ALIX, TSG101, and CD9 in WCLs and sEV preparations isolated from conditioned medium of WT, C9orf72 KO, SMCR8 KO, and C9orf72/SMCR8 double-knockout (dKO) BV2 cells. β-actin was the WCL loading control. Equal numbers of cells were plated, and conditioned medium volumes were equalized across genotypes. (F) Quantification of sEV-associated marker levels in (E), normalized to cellular β-actin and expressed as fold change relative to WT, which was set to 1. n = 3 independent experiments. (G) Immunoblot analysis of ALIX, TSG101, and CD81 in WCLs and sEV preparations from conditioned medium of WT and C9orf72 KO HeLa cells. β-actin was the WCL loading control. (H) Quantification of sEV-associated marker levels in (G), normalized to cellular β-actin and expressed as fold change relative to WT, which was set to 1. n = 3 independent experiments. (I, J) Nanoparticle tracking analysis of sEV preparations from conditioned medium of WT and C9orf72 KO BV2 cells, showing particle concentration (original concentration) (I) and particle-size distribution (J). n = 3 independent preparations. (K) Representative negative-stain transmission electron micrographs of sEVs purified from conditioned medium of WT and C9orf72 KO BV2 cells. Vesicles showed the cup-shaped morphology and size range (≈50-150 nm) typical of sEVs. Boxed regions are shown enlarged on the right. Scale bars: 200 nm Data are presented as mean ± SD. Statistical significance was assessed by two-tailed unpaired Student’s t-test (B, D, H, I) or one-way ANOVA with Dunnett’s multiple-comparisons test (F). *P < 0.05; **P < 0.01.

We next asked whether increased sEV-associated protein output was a broader consequence of disrupting the C9orf72-SMCR8 complex. Genetic ablation of C9orf72, SMCR8, or both increased the abundance of sEV-associated markers in preparations isolated from BV2 microglial cell-conditioned medium (Fig. 1E, F). Comparable increases were observed after C9orf72 knockout or SMCR8 loss in HeLa, HEK293, and RAW264.7 cells (Fig. 1G, H and Supplementary Fig. S1A-I). Thus, increased extracellular sEV-associated marker abundance was observed across multiple cell types and genetic perturbations.

Given the inflammatory phenotype of C9-KO mice and the role of microglia in neuroinflammation, we focused subsequent analyses of sEV composition on microglial preparations. Because increased immunoblot signals can reflect changes in particle number, marker abundance per particle, or both, we independently quantified extracellular particles by nanoparticle tracking analysis. Preparations from C9-KO BV2 cells contained significantly more particles than WT preparations, without a major shift in the particle-size distribution (Fig. 1I-J). Transmission electron microscopy revealed vesicles approximately 50-150 nm in diameter with morphology consistent with sEVs in both genotypes (Fig. 1K). Together, these findings show increased sEV-associated protein output across several cultured cell types, with increased extracellular particle yield confirmed in C9-KO BV2 cells. C9-KO plasma also contained higher levels of sEV-associated proteins.

### C9orf72 loss promotes CD63-positive compartment exocytosis and RAB27A-dependent sEV release

Increased extracellular vesicle abundance can arise from altered vesicle biogenesis, enhanced release, or reduced uptake and clearance. Given prior links between C9orf72 and endolysosomal trafficking, we first examined whether the increased sEV output in C9orf72 KO (C9-KO) cells reflects altered MVB positioning and exocytic release. Because HeLa cells support quantitative live-cell imaging and recapitulate the sEV marker increase observed in microglia (Fig. 1), we performed mechanistic analyses in WT and C9-KO HeLa cells.

We first asked whether C9orf72 loss alters the intracellular distribution of late endocytic compartments. Using CD63 as a marker of late endosomes/MVBs, we found that C9-KO HeLa cells displayed increased total CD63 fluorescence and a pronounced redistribution of CD63-positive structures from the juxtanuclear region toward the cell periphery (Fig. 2A, C, E). This redistribution was not restricted to CD63: ARL8-positive compartments, which traffic outward via the BORC-ARL8-SKIP/PLEKHM2 pathway, showed a parallel peripheral shift (Fig. 2A, D), consistent with a broader change in late endocytic organelle positioning. Peripheral redistribution of CD63 was also observed in C9orf72-deficient A549 and HEK293 cells (Supplementary Fig. S2A-D). Re-expression of C9orf72-GFP in C9-KO HeLa cells partially restored the juxtanuclear distribution of CD63-positive compartments (Fig. 2B, F), confirming the specificity of the phenotype to C9orf72 loss.

**Figure 2.**
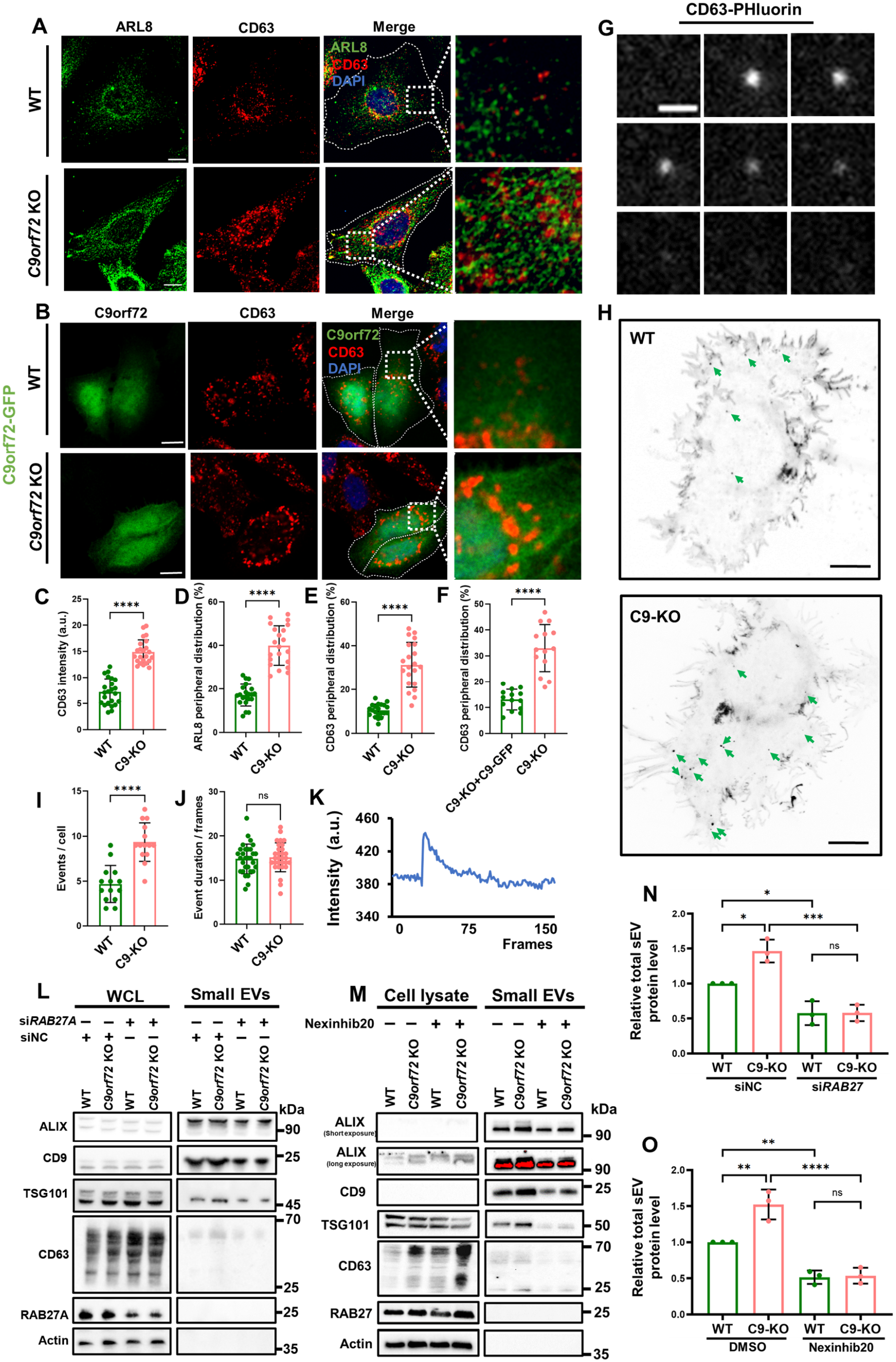
C9orf72 loss promotes peripheral redistribution of CD63-positive compartments, increases CD63-positive exocytic events, and drives RAB27A-dependent sEV release. (A) Representative immunofluorescence images of WT and C9orf72 KO HeLa cells stained for ARL8 (green) and CD63 (red). Dashed white outlines indicate cell boundaries. Scale bars, 10 μm. (B) Representative images of CD63 immunostaining (red) in WT and C9orf72 KO HeLa cells transiently expressing C9orf72-GFP (green). Scale bars: 10 μm. (C-F) Quantification of total cellular CD63 fluorescence intensity and the peripheral distribution of ARL8- and CD63-positive compartments. (C) total CD63 fluorescence intensity in WT and C9orf72 KO cells; (D) peripheral distribution of ARL8 in WT and C9orf72 KO cells; (E) peripheral distribution of CD63 in WT and C9orf72 KO cells; and (F) peripheral distribution of CD63 following C9orf72-GFP re-expression. Each point represents one cell; data were collected from three independent experiments. (G, K) Representative time-lapse images of a CD63-pHluorin-positive exocytic event in a HeLa cell. (G) transient appearance of the pHluorin signal. (K) fluorescence-intensity trace illustrating the signal amplitude and duration, measured in frames. Scale bar, 2 μm. (H)Cumulative maps of CD63-pHluorin-positive exocytic events in representative WT and C9orf72 KO HeLa cells during a 180-s imaging period. Each arrowhead indicates one event. Scale bars, 10 μm. (I) Quantification of the number of CD63-pHluorin-positive exocytic events per cell during a 180-s imaging period. Each point represents one cell. n = 14 cells per genotype, pooled from three independent experiments. (J) Quantification of CD63-pHluorin fluorescence-event duration in WT and C9orf72 KO HeLa cells. Each point represents one event. n = 30 events from 10 cells per genotype across three independent experiments. (L) Immunoblot analysis of ALIX, CD9, CD63, and TSG101 in whole-cell lysates (WCLs) and sEV preparations from conditioned medium of WT and C9orf72 KO HeLa cells transfected with non-targeting siRNA (siNC) or RAB27A-targeting siRNA (*siRAB27A*). RAB27A knockdown efficiency was verified in the WCLs. β-actin served as the WCL loading control. (M)Immunoblot analysis of ALIX, CD9, TSG101, and CD63 in sEV preparations isolated from conditioned medium of WT and C9orf72 KO HeLa cells treated with DMSO or Nexinhib20, a reported inhibitor of the RAB27A, at 5 μM for 36 h. β-actin in the corresponding cell lysates was used for normalization. (N) Quantification of sEV-associated marker levels in (L), normalized to cellular β-actin and expressed as fold change relative to WT cells transfected with siNC, which were set to 1. n = 3 independent experiments. (O)Quantification of sEV-associated marker levels in (M), normalized to cellular β-actin and expressed as fold change relative to DMSO-treated WT cells, which were set to 1. n = 3 independent experiments. Data are presented as mean ± SD. Statistical significance was assessed by two-tailed unpaired Student’s t-test (C-F, I, J) or two-way ANOVA with multiple-comparisons test (N, O). *P < 0.05; **P < 0.01; ***P < 0.001; ****P < 0.0001; ns, not significant.

To determine whether this peripheral redistribution translates into altered exocytic activity at the plasma membrane, we used CD63-pHluorin, a pH-sensitive reporter quenched in the acidic MVB/lysosomal lumen and dequenched upon fusion with the plasma membrane(Singh et al., 2026). Live-cell imaging revealed that C9-KO HeLa cells exhibited significantly more CD63-pHluorin fusion events per cell than WT cells over a 180-s window (Fig. 2G-K), whereas the duration of individual events was not significantly different (Fig. 2J). Thus, C9orf72 loss increased the frequency of detected CD63-pHluorin-positive exocytic events, whereas their fluorescence duration did not differ significantly.

Finally, we asked whether the increased sEV output requires RAB27A, a canonical regulator of MVB docking and exocytosis (Ostrowski et al., 2010). siRNA-mediated depletion of RAB27A reduced sEV-associated marker levels in both WT and C9-KO preparations, eliminating the difference between genotypes (Fig. 2L, N). Treatment with Nexinhib20, an inhibitor of RAB27A(Johnson et al., 2016), produced a similar effect (Fig. 2M, O). Together, these findings link C9orf72 loss to peripheral redistribution of CD63-positive late endocytic compartments, increased frequency of MVB/lysosomal-plasma membrane fusion events, and RAB27A-dependent sEV release.

### C9orf72 deficiency causes accumulation of enlarged early and late endosomal compartments

The peripheral redistribution and increased secretion of CD63-positive compartments could reflect either a specific defect in MVB positioning and fusion or broader perturbation of the endolysosomal pathway upstream of MVBs. To distinguish these possibilities, we examined whether earlier stations of the endocytic pathway were also affected in C9orf72 KO cells.

Immunofluorescence analysis of WT and C9orf72 KO HeLa cells revealed increased intensity and enlarged sizes of EEA1-positive and RAB5-positive early endosomal puncta, together with enlargement of RAB7-positive late endosomal compartments (Fig. 3A-F). Puncta size-distribution analysis showed a shift toward larger structures in C9orf72 KO cells, with an increased proportion of large puncta (>1 μm²) (Fig. 3B, D, F, Bottom panel). Because protein-marker intensity can increase independently of membrane expansion, we sought an orthogonal measure of early endosomal identity that is independent of protein abundance. We therefore used 2×FYVE-mCherry, a biosensor that binds phosphatidylinositol 3-phosphate [PI(3)P], the lipid hallmark of early endosomal membranes(Radulovic et al., 2026). FYVE-positive puncta were larger and more clustered in C9orf72 KO cells than in WT controls (Fig. 3G, H), confirming that early endosomal membranes themselves are expanded, not merely that EEA1 protein is more abundant on structures of normal size. This phenotype was not restricted to HeLa cells: C9orf72 KO A549 and HEK293 cells also exhibited increased EEA1 fluorescence intensity (Supplementary Fig. S3A-D).

**Figure 3.**
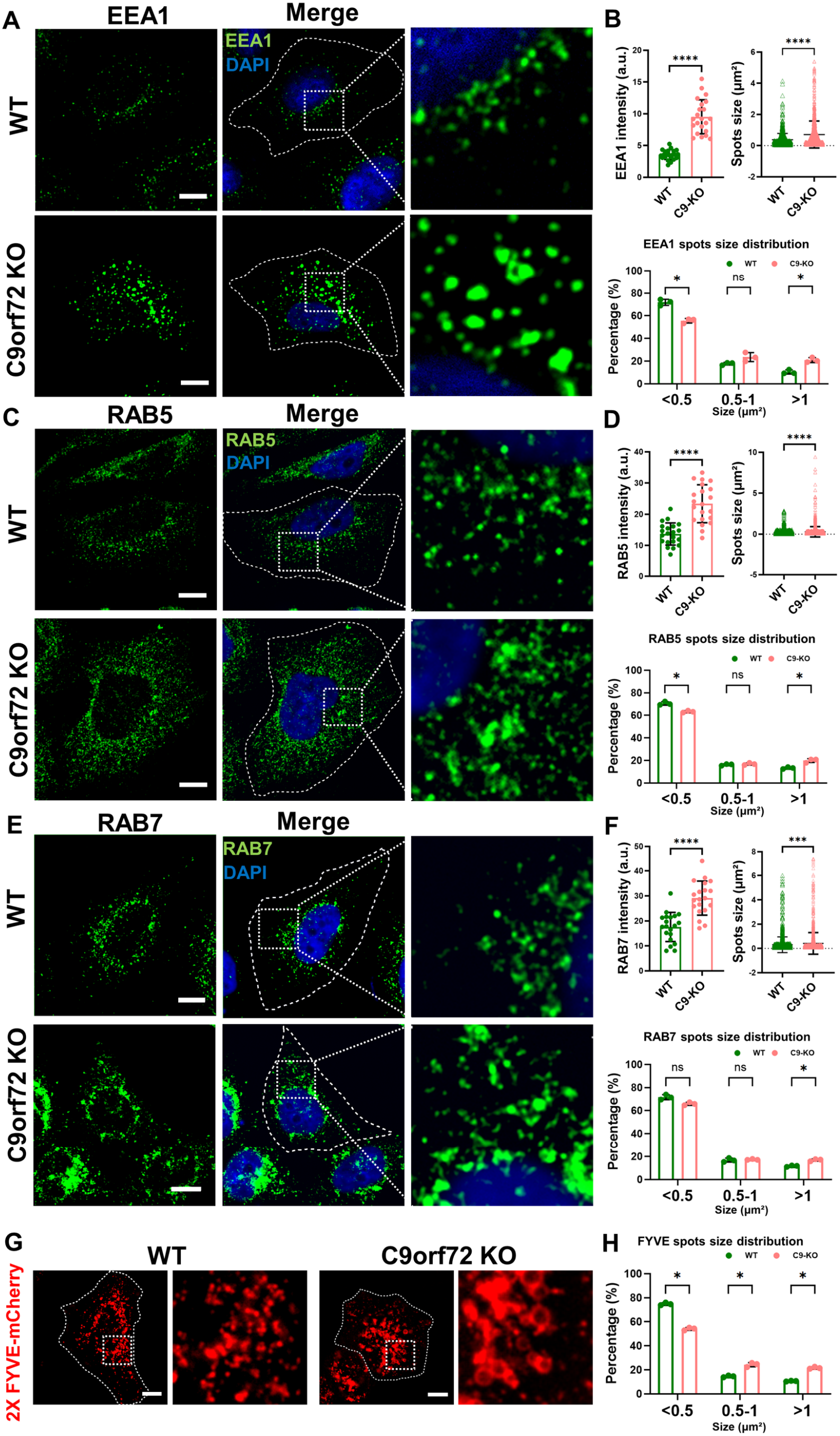
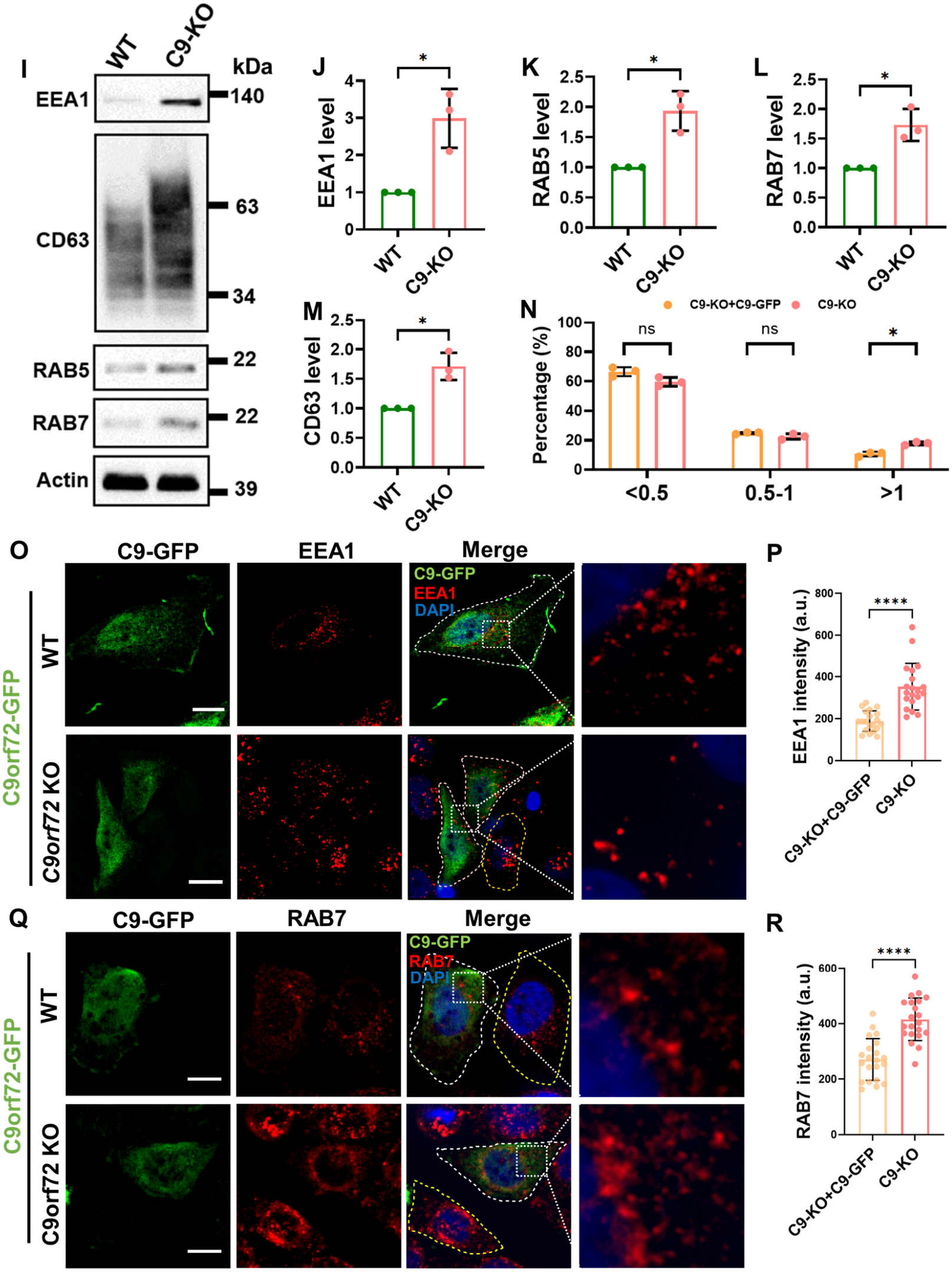
C9orf72 loss disrupts endosomal homeostasis, leading to accumulation of enlarged early and late endosomes. (A, C, E) Representative immunofluorescence images of WT and C9orf72 KO HeLa cells stained separately for EEA1, RAB5, or RAB7, each shown in green. Nuclei were counterstained with DAPI (blue). Dashed outlines mark cell boundaries; boxed regions are shown enlarged on the right. Scale bars: 10 μm. (B, D, F) Quantification of the images in (A, C, E). Top left, mean cellular fluorescence intensity of EEA1, RAB5, and RAB7 (arbitrary units, a.u.). Each data point represents an individual cell (n = 21 cells per genotype from three independent experiments). Top right, individual punctum areas (μm²) for each marker. Each data point represents an individual punctum. Bottom, size-class distributions of puncta classified as small (< 0.5 μm²), medium (0.5–1 μm²), or large (> 1 μm²), expressed as percentages of the total puncta analysed within each independent experiment. For punctum area and size-distribution analyses, 300 puncta per genotype were analysed in each of three independent experiments. n = 3 independent experiments. (G) Representative fluorescence images of WT and C9orf72 KO HeLa cells transiently expressing 2×FYVE-mCherry, a fluorescent reporter that binds phosphatidylinositol 3-phosphate [PI(3)P] enriched on early endosomal membranes. Dashed outlines mark cell boundaries; boxed regions are shown enlarged on the right. Scale bars: 10 μm. (H) Size-class distribution of FYVE-positive puncta in (G). Puncta were measured in 15 cells per genotype from three independent experiments. (I) Immunoblot analysis of EEA1, RAB5, RAB7 and CD63 in whole-cell lysates from WT and C9-KO HeLa cells. β-actin serves as loading control. (J-M) Quantification of protein levels in (I), normalized to β-actin and expressed as fold change relative to WT, which was set to 1. n = 3 independent experiments. (N) Quantification of EEA1 punctum-area distributions in (O), analyzed as described in (B). n = 21 cells per condition from three independent experiments. (O) Representative images of WT and C9orf72 KO HeLa cells transiently expressing C9orf72-GFP (green) and immunostained for EEA1 (red). Boxed regions are shown enlarged on the right. Scale bars: 10 μm. (P) Quantification of EEA1 fluorescence intensity in (O), analyzed as described in (B). n = 21 cells per condition from three independent experiments. (Q) Representative images of WT and C9orf72 KO HeLa cells transiently expressing C9orf72-GFP (green) and immunostained for RAB7 (red). Boxed regions are shown enlarged on the right. Scale bars: 10 μm. (R) Quantification of mean cellular RAB7 fluorescence intensity in (Q), comparing C9orf72 KO cells with and without C9orf72-GFP re-expression. n = 21 cells per condition, pooled from three independent experiments. Data are presented as mean ± SD. Statistical significance was assessed by two-tailed unpaired Student’s t-test. *P < 0.05; ****P < 0.0001; ns, not significant.

To determine whether the expanded compartments reflected changes in total endosomal protein abundance or purely morphological reorganization, we performed immunoblotting of whole-cell lysates. EEA1, RAB5, RAB7, and CD63 were all elevated in C9orf72 KO cells (Fig. 3I-M), indicating that marker accumulation accompanies the morphological expansion. Notably, total cellular CD63 was elevated despite the increased sEV-associated CD63 release observed in Figure 2, suggesting that enhanced biogenesis and/or reduced degradation of CD63-positive compartments accompanies their peripheral redistribution and increased secretion. Re-expression of C9orf72-GFP in C9orf72 KO cells reduced EEA1 and RAB7 fluorescence intensity (Fig. 3N-R), consistent with a partial rescue of the endosomal expansion phenotype. SMCR8 KO HeLa cells displayed similar phenotypes, including increased EEA1, RAB5, and RAB7 fluorescence intensity and increased peripheral distribution of CD63 (Supplementary Fig. S3E-L). The convergent phenotypes in C9orf72 KO and SMCR8 KO cells are consistent with our previous demonstration that C9orf72 and SMCR8 function as an obligate complex(Li et al., 2026); disruption of either subunit destabilizes the complex and perturbs endosomal homeostasis.

### C9orf72 deficiency delays endosomal cargo progression and reduces CD63-LAMP1 colocalization

The endosomal expansion raised the question of where C9orf72 acts within the endocytic pathway. We first examined whether endogenous C9orf72 associates with early endosomes by co-immunostaining WT HeLa cells for C9orf72 and EEA1. Most C9orf72 signal was diffuse and cytosolic, consistent with its established localization as part of the cytosolic C9orf72-SMCR8-WDR41 complex. A smaller punctate pool was associated with EEA1-positive early endosomes (Fig. 4A, B; arrowheads), suggesting that a fraction of C9orf72 is dynamically recruited onto early endosomal membranes. This signal was absent in C9orf72 KO cells, confirming antibody specificity and validating the use of this antibody for all subsequent C9orf72 immunofluorescence in this study.

**Figure 4.**
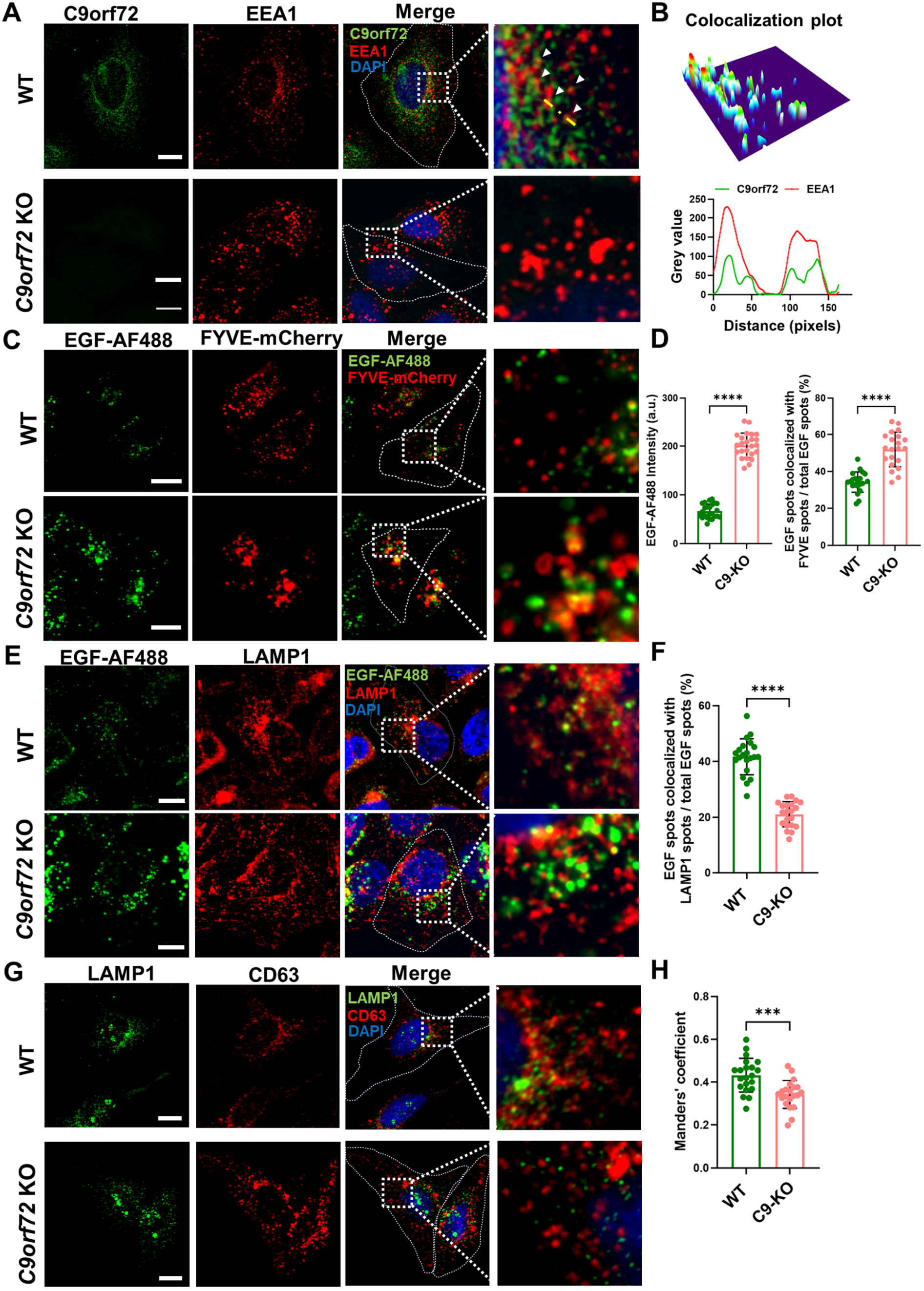
C9orf72 loss impairs endosomal cargo progression and reduces CD63-LAMP1 colocalization. (A) Representative immunofluorescence images of WT and C9orf72 KO HeLa cells co-stained for C9orf72 (green) and EEA1 (red), with DAPI (blue) counterstain. C9orf72 KO cells served as a negative control to confirm the specificity of the C9orf72 antibody. Dashed outlines mark cell boundaries; boxed regions are shown enlarged on the right, and arrowheads indicate representative C9orf72 puncta coincident with EEA1-positive early endosomes. Scale bars: 10 μm. (B) Colocalization analysis of the boxed region in (A). Top, two-channel fluorescence-intensity surface plot illustrating spatial overlap between C9orf72 and EEA1 signals. Bottom, line-scan intensity profiles of C9orf72 (green) and EEA1 (red) along the dashed yellow line in (A), with coincident intensity peaks indicating sites of colocalization. (C) Representative confocal images of WT and C9orf72 KO HeLa cells transiently expressing 2×FYVE-mCherry (red) and subjected to an EGF-Alexa Fluor 488 (EGF-AF488; green) pulse-chase assay. Cells were pulsed with 100 ng/mL EGF-AF488 for 20 min at 37 °C, washed, and chased for 60 min in complete medium without EGF-AF488. Dashed outlines mark cell boundaries; boxed regions are shown enlarged on the right. Scale bars: 10 μm. (D) Quantification of the images in (C). Left, mean cellular EGF-AF488 fluorescence intensity (arbitrary units, a.u.). Right, fraction of EGF-AF488-positive puncta overlapping 2×FYVE-mCherry-positive early endosomes (EGF signal in FYVE compartments / total EGF signal). Each point represents one cell; n = 21 cells per genotype, pooled from three independent experiments. (E) Representative confocal images of WT and C9orf72 KO HeLa cells subjected to the EGF-AF488 pulse-chase assay described in (C), fixed after the 60-min chase, and immunostained for LAMP1 (red), with DAPI (blue) counterstain. Dashed outlines mark cell boundaries; boxed regions are shown enlarged on the right. Scale bars: 10 μm. (F) Quantification of the fraction of EGF-AF488-positive puncta overlapping LAMP1-positive compartments (EGF signal in LAMP1 compartments / total EGF signal) in (E). Each point represents one cell; n = 21 cells per genotype, pooled from three independent experiments. (G) Representative immunofluorescence images of WT and C9orf72 KO HeLa cells co-stained for LAMP1 (green) and CD63 (red), with DAPI (blue) counterstain. Dashed outlines mark cell boundaries; boxed regions are shown enlarged on the right. Scale bars: 10 μm. (H) Quantification of CD63-LAMP1 colocalization in (G), expressed as Manders’ coefficient. Each point represents one cell; n = 21 cells per genotype, pooled from three independent experiments. Data are presented as mean ± SD. Statistical significance was assessed by two-tailed unpaired Student’s t-test. ***P < 0.001; ****P < 0.0001.

To determine whether the endosomal structural abnormalities in C9orf72 KO cells (Fig. 3) are accompanied by defective cargo transport, we followed internalized EGF-Alexa Fluor 488 (EGF-AF488) in a pulse-chase assay. Cells were pulsed with EGF-AF488 for 20 min, washed, and chased for 60 min in serum-containing medium. After the chase, WT cells had efficiently cleared most EGF-AF488 from 2×FYVE-mCherry-labeled early endosomes, whereas C9orf72 KO cells retained substantially higher levels of EGF-AF488 (Fig. 4C, D). C9orf72 KO cells showed both increased total cellular EGF-AF488 fluorescence, indicating reduced cargo clearance, and an increased fraction of EGF-AF488 colocalizing with FYVE-positive early endosomes, indicating prolonged retention of the cargo within this compartment.

To test whether delayed early endosomal exit translates into reduced delivery to downstream compartments, we quantified EGF-AF488 colocalization with LAMP1-positive late endosomes and lysosomes after the 60-min chase. EGF-LAMP1 colocalization was significantly lower in C9orf72 KO cells than in WT cells (Fig. 4E, F), indicating that less internalized EGF reaches LAMP1-positive compartments and consistent with impaired cargo progression through the endolysosomal pathway.

Finally, we examined the spatial relationship between the two late endocytic markers CD63 and LAMP1. CD63-LAMP1 colocalization was reduced in C9orf72 KO cells compared with WT controls (Fig. 4G, H). This decoupling of CD63 from LAMP1-positive degradative compartments is consistent with the increased sEV secretion observed in Figure 2: CD63-positive MVBs appear to be preferentially routed toward plasma-membrane fusion and secretion rather than toward degradation, reducing their steady-state overlap with LAMP1.

Together, these experiments demonstrate three complementary features of a trafficking defect in C9-KO cells: (i) prolonged retention of internalized EGF in FYVE-positive early endosomes, (ii) reduced delivery of EGF to LAMP1-positive compartments, and (iii) diminished spatial overlap between CD63 and LAMP1. These findings collectively support a defect in endosomal cargo progression upon C9orf72 loss.

### C9orf72 loss delays RAB5-to-RAB7 conversion and prolongs mixed endosomal identity

The coexistence of high intensity and enlarged early (EEA1, RAB5) and late (RAB7) endosome markers(Fig. 3) and the delayed cargo transit from early to late endosomes (Fig. 4) both pointed to a defect in the canonical RAB5-to-RAB7 conversion step, the molecular switch that defines early-to-late endosomal maturation(Huotari & Helenius, 2011; Poteryaev et al., 2010). We therefore examined this conversion directly in living cells. We performed live-cell confocal imaging of WT and C9orf72 KO HeLa cells co-expressing GFP-RAB5 and mCherry-RAB7, tracking individual endosomes through the conversion event. In WT cells, endosomes exhibited the canonical pattern: a progressive decline in RAB5 fluorescence coincident with acquisition of RAB7. In C9orf72 KO cells, by contrast, RAB5 fluorescence persisted well after RAB7 recruitment. The conversion interval, defined as the time between the first appearance of mCherry-RAB7 above a defined threshold on a GFP-RAB5-positive endosome and a 75% decrease in GFP-RAB5 fluorescence from its peak, was significantly prolonged in C9orf72 KO cells (Fig. 5A-C). Consistent with this delay, static imaging revealed increased colocalization of RAB5 with RAB7 (Fig. 5D, E) and, using endogenous markers, of EEA1 with RAB7 (Fig. 5F, G).

**Figure 5.**
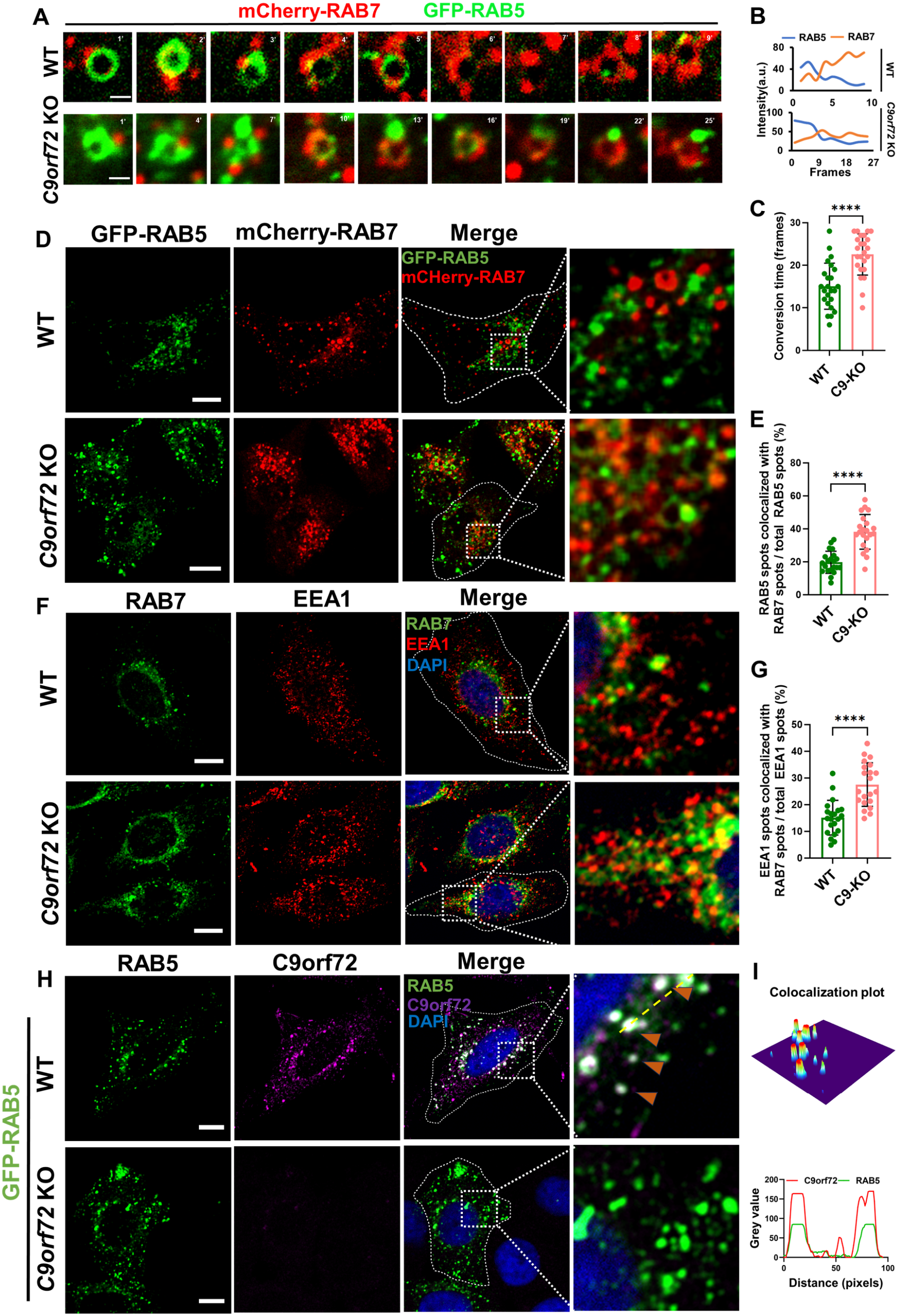
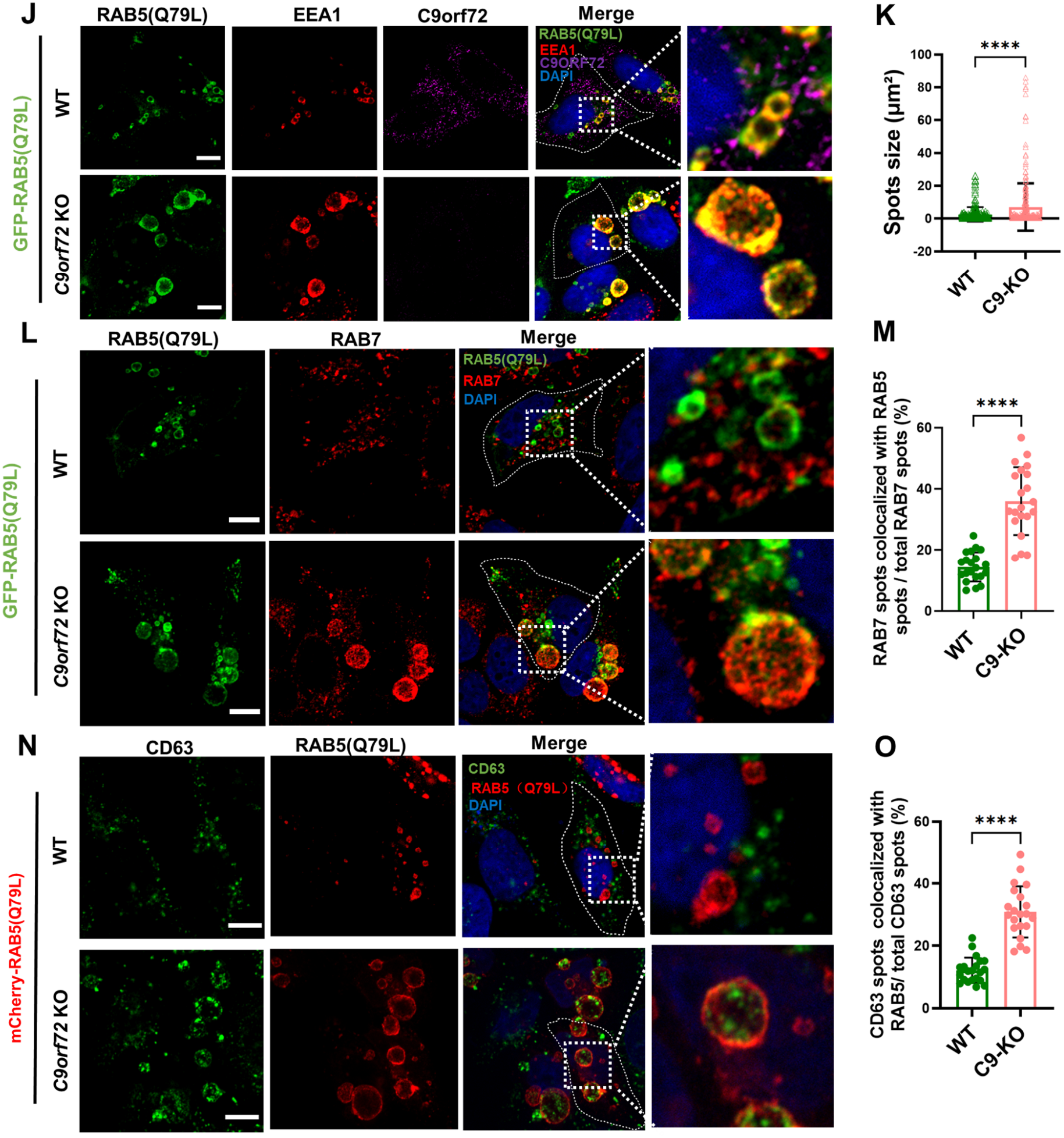
Loss of C9orf72 delays RAB5-to-RAB7 conversion and prolongs overlap between early and late endosomal identities. (A) Representative time-lapse confocal images of individual endosomes in WT and C9orf72 KO HeLa cells co-expressing GFP-RAB5 (green) and mCherry-RAB7 (red), illustrating the progressive loss of RAB5 and the concomitant gain of RAB7 signal during endosomal maturation. Scale bar: 1 μm. (B) Representative fluorescence-intensity traces for GFP-RAB5 (blue) and mCherry-RAB7 (orange) on the endosomes shown in (A), plotted over the imaging period (frames). (C) Quantification of the RAB5-to-RAB7 conversion time in WT and C9orf72 KO cells. Conversion time was defined as the interval between the first detectable mCherry-RAB7 signal on a GFP-RAB5-positive endosome and a 75% decrease in GFP-RAB5 fluorescence from its peak. Each point represents one endosome; n = 24 endosomes per genotype, pooled from three independent experiments. (D) Representative fluorescence images of WT and C9orf72 KO HeLa cells co-expressing GFP-RAB5 (green) and mCherry-RAB7 (red). Boxed regions are shown at higher magnification in the adjacent panels. Scale bars, 10 μm. (E) Quantification of GFP-RAB5/mCherry-RAB7 colocalization (RAB5 signal overlapping RAB7 / total RAB5 signal) in (D). Each point represents one cell; n = 21 cells per genotype, pooled from three independent experiments. (F) Representative immunofluorescence images of WT and C9orf72 KO HeLa cells stained for EEA1 (red) and RAB7 (green). Boxed regions are shown at higher magnification in the adjacent panels. Scale bars, 10 μm. (G) Quantification of EEA1/RAB7 colocalization (EEA1 signal overlapping RAB7 / total EEA1 signal) in (F). Each point represents one cell; n = 21 cells per genotype, pooled from three independent experiments. (H) Representative confocal images of WT and C9orf72 KO HeLa cells transiently expressing GFP-RAB5 (green) and immunostained for C9orf72 (magenta), with DAPI (blue) counterstain. C9orf72 KO cells served as a negative control to confirm antibody specificity. Dashed outlines mark cell boundaries; boxed regions are shown enlarged on the right, and arrowheads indicate representative puncta coincident for GFP-RAB5 and C9orf72. Scale bars: 10 μm. (I) Colocalization analysis of the boxed region in (H). Top, two-channel fluorescence-intensity surface plot illustrating spatial overlap between C9orf72 and GFP-RAB5 signals. Bottom, line-scan intensity profiles of C9orf72 (red) and GFP-RAB5 (green) along the dashed yellow line in (H), with coincident intensity peaks indicating sites of colocalization. (J) Representative confocal images of WT and C9orf72 KO HeLa cells transiently expressing the constitutively active mutant GFP-RAB5(Q79L) (green) and co-immunostained for EEA1 (red) and C9orf72 (magenta), with DAPI (blue) counterstain. Dashed outlines mark cell boundaries; boxed regions are shown enlarged on the right. Scale bars: 10 μm. (K) Quantification of GFP-RAB5(Q79L)-positive punctum area in (J). Each point represents one punctum; n = 300 puncta per genotype, pooled from three independent experiments. (L) Representative confocal images of WT and C9orf72 KO HeLa cells transiently expressing GFP-RAB5(Q79L) (green) and immunostained for RAB7 (red), with DAPI (blue) counterstain. Dashed outlines mark cell boundaries; boxed regions are shown enlarged on the right. Scale bars: 10 μm. (M) Quantification of RAB7 and GFP-RAB5(Q79L) colocalization (RAB7 signal overlapping RAB5(Q79L) / total RAB7 signal) in (L). Each point represents one cell; n = 30 cells per genotype, pooled from three independent experiments. (N) Representative confocal images of WT and C9orf72 KO HeLa cells transiently expressing mCherry-RAB5(Q79L) (red) and immunostained for CD63 (green), with DAPI (blue) counterstain. Dashed outlines mark cell boundaries; boxed regions are shown enlarged on the right. Scale bars: 10 μm. (O) Quantification of CD63/mCherry-RAB5(Q79L) colocalization (CD63 signal overlapping RAB5(Q79L) / total CD63 signal) in (N). Each point represents one cell; n = 30 cells per genotype, pooled from three independent experiments. Data are presented as mean ± SD. Statistical significance was assessed by two-tailed unpaired Student’s t-test. ****P < 0.0001.

We next asked whether endogenous C9orf72 is positioned to act on RAB5-positive endosomes. In WT HeLa cells expressing GFP-RAB5, endogenous C9orf72 showed a partial, punctate colocalization with GFP-RAB5, as visualized by two-channel surface plots and coincident peaks in the corresponding line-scan intensity profiles (Fig. 5H, I). The punctate C9orf72 signal was absent in C9-KO cells, confirming antibody specificity. These observations indicate that a subset of endogenous C9orf72 associates with RAB5-positive endosomes, consistent with a role for C9orf72 at this step of endosomal maturation. Quantitative colocalization analysis revealed lower spatial overlap of endogenous C9orf72 with WT RAB7 and RAB7(Q67L) than with WT RAB5 and RAB5(Q79L), respectively (Supplementary Fig. S5A–C). To probe the consequence of C9orf72 loss under conditions of sustained RAB5 activation, we expressed the hydrolysis-impaired, constitutively active mutant RAB5(Q79L), which produces characteristically enlarged early endosomes. In WT cells, RAB5(Q79L) generated enlarged EEA1-positive endosomes, to which endogenous C9orf72 was strongly recruited (Fig. 5J). Endosomal enlargement and clustering were significantly more pronounced in C9-KO cells (Fig. 5J, K and Supplementary Fig. S4A, B). A comparable amplification of the RAB5(Q79L) phenotype was observed in C9orf72 KO BV2 microglial cells and in C9orf72-knockdown HEK293 cells (Supplementary Fig. S4C-F), indicating that C9orf72 loss exacerbates endosomal disorganization under conditions of prolonged RAB5 activity across cell types. In parallel, expression of WT RAB7, RAB7(T22N), or RAB7(Q67L) did not reveal an obvious correction of the abnormal endosomal organization in C9orf72-deficient cells under the conditions examined (Supplementary Fig. S5D-G).

We then examined the identity of these persistent RAB5(Q79L)-positive compartments. In C9orf72 KO cells, RAB5(Q79L)-positive structures showed significantly greater association with RAB7 than in WT cells (Fig. 5L, M). CD63 signal similarly accumulated on and within RAB5(Q79L)-positive rings in C9orf72 KO cells, whereas in WT cells CD63-positive structures remained largely segregated from RAB5(Q79L)-positive compartments (Fig. 5N, O). The appearance of CD63 within the lumen of RAB5(Q79L) compartments in C9orf72 KO cells is particularly notable, as CD63 is normally incorporated into intraluminal vesicles of RAB7-positive late endosomes/MVBs; its presence on persistently RAB5-active compartments suggests inappropriate acquisition of late endosomal luminal character on compartments that retain early endosomal identity.

Taken together with the live-cell conversion measurements (Fig. 5A-C) and the reduced CD63-LAMP1 colocalization (Fig. 4G, H), these data support a model in which C9orf72 loss delays the switch from RAB5- to RAB7-dominated endosomal identity. The result is an expanded population of hybrid early/late endosomes bearing mixed marker composition, delayed cargo transit, and disrupted segregation of CD63- and LAMP1-containing compartments. This model provides a mechanistic framework for the broader endolysosomal reorganization and altered sEV secretion observed in C9orf72-deficient cells.

### The C9orf72-SMCR8 complex associates with RAB5 and stimulates its GTP hydrolysis

We first asked whether C9orf72 associates with RAB5 in cells. Immunoprecipitation of endogenous C9orf72 recovered RAB5 from WT but not C9-KO lysates (Fig. 6A, E). Reciprocally, RAB5 immunoprecipitation recovered C9orf72 from WT lysates, whereas C9orf72 signal was absent in C9-KO samples and IgG controls (Fig. 6B, F). We next performed in vitro pull-down assays using C9orf72 immunoprecipitated from mammalian cell lysates as bait. C9orf72 associated with purified recombinant RAB5, with no significant differences in binding among WT RAB5, the constitutively active Q79L mutant, and the dominant-negative S34N mutant under the assay conditions (Fig. 6C, G). WT C9orf72-GFP and C9orf72(W33A)-GFP were purified from HeLa cells at comparable levels (Supplementary Fig. S6A) and all RAB5 variants were purified as recombinant proteins from *Escherichia coli* (Supplementary Fig. S6B). Immunoblotting confirmed the co-precipitation of SMCR8 with C9orf72 in the pull-down assays (Fig. 6C, D).

**Figure 6.**
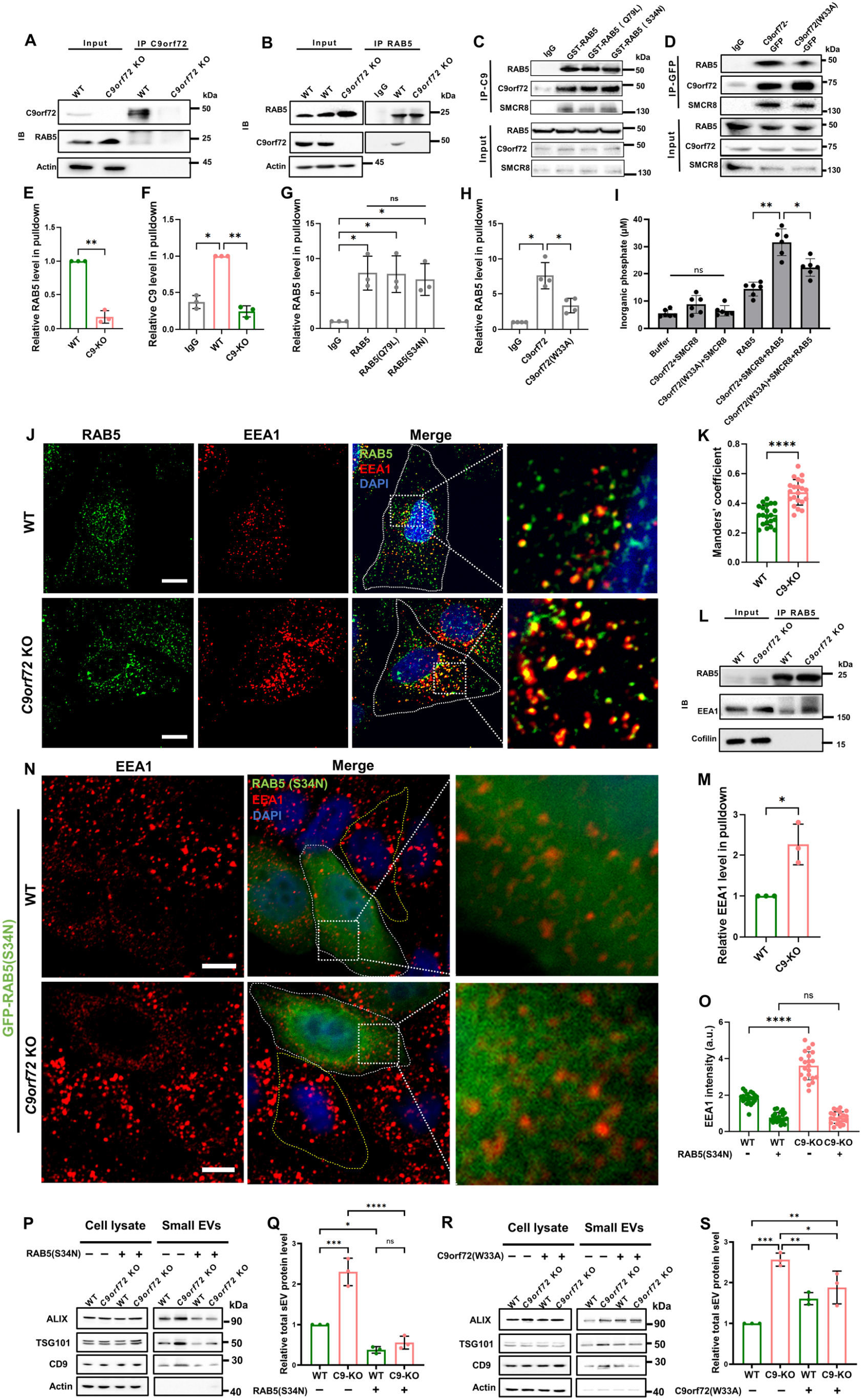
C9orf72 associates with RAB5, and the C9orf72-SMCR8 complex stimulates RAB5 GTP hydrolysis in vitro. (A) Co-immunoprecipitation (co-IP) analysis of endogenous C9orf72 and RAB5 in WT and C9orf72 KO HeLa cell lysates. Lysates were immunoprecipitated with an anti-C9orf72 antibody, and precipitates were probed by immunoblot for RAB5 and C9orf72. Lysates from C9orf72 KO cells served as a specificity control. β-actin in the input serves as a loading control. (B) Reciprocal co-immunoprecipitation analysis of endogenous RAB5 and C9orf72. Lysates from WT and C9orf72 KO HeLa cells were immunoprecipitated with an anti-RAB5 antibody or control IgG and immunoblotted for C9orf72 and RAB5. (C) In vitro pull-down assay for C9orf72 binding to RAB5 nucleotide-state mutants. C9orf72 purified from BV2 cell lysates was immobilized and incubated with purified GST-tagged WT RAB5, RAB5(Q79L) and RAB5(S34N). IgG served as negative control; bound proteins were detected by immunoblotting. Purified RAB5 RAB5(Q79L) and RAB5(S34N) are shown in supplementary figure 6. (D) Co-immunoprecipitation analysis of WT C9orf72-GFP and C9orf72(W33A)-GFP in transfected HeLa cells. Cell lysates were immunoprecipitated with anti-GFP antibody and incubated with purified GST-tagged WT RAB5. SMCR8 immunoblotting in (C) and (D) confirms co-precipitation of the C9orf72-SMCR8 complex from cell lysates. (E) Quantification of RAB5 recovered in C9orf72 immunoprecipitates in (A), normalized to cellular β-actin and expressed relative to WT, which was set to 1. n = 3 independent experiments. (F) Quantification of C9orf72 recovered in RAB5 immunoprecipitates in (B), normalized to cellular β-actin and expressed relative to WT, which was set to 1. n = 3 independent experiments. (G) Quantification of RAB5 variants recovered in C9orf72 immunoprecipitates in (C), normalized to the corresponding input RAB5 levels and expressed relative to the IgG control. n = 3 independent experiments. (H) Quantification of RAB5 recovered with WT C9orf72-GFP or C9orf72(W33A)-GFP in (D), normalized to input RAB5 and expressed relative to the IgG control. n = 4 independent experiments. (I) In vitro endpoint GTP hydrolysis assay using purified recombinant RAB5 and immunoprecipitated C9orf72-SMCR8 preparations containing either WT C9orf72 or C9orf72(W33A). GTP hydrolysis was assessed by colorimetric detection of inorganic phosphate released after incubation at 37 °C for 30 min, with absorbance measured at 630 nm. RAB5 alone and C9orf72-SMCR8 preparations alone served as controls. Each data point represents an independent experiment (n = 6). (J) Representative immunofluorescence images of WT and C9orf72 KO HeLa cells co-stained for RAB5 (green) and its effector EEA1 (red), with DAPI (blue) counterstain. Dashed outlines mark cell boundaries; boxed regions are shown enlarged on the right. Scale bars: 10 μm. (K) Quantification of RAB5-EEA1 colocalization in (J), expressed as a Manders’ coefficient. Each point represents one cell; n = 21 cells per genotype, pooled from three independent experiments. (L) Co-IP analysis of the RAB5-EEA1 interaction in WT and C9orf72 KO HeLa cells. Endogenous RAB5 was immunoprecipitated with an anti-RAB5 antibody, and associated EEA1 was detected by immunoblot. Cofilin in the input serves as a loading control. (M) Quantification of EEA1 recovered in RAB5 immunoprecipitates in (L), normalized to total input RAB5 and expressed relative to WT, which was set to 1. n = 3 independent experiments. (N) Representative confocal images of WT and C9orf72 KO HeLa cells transiently expressing dominant-negative GFP-RAB5(S34N) (green) and immunostained for EEA1 (red), with DAPI (blue) counterstain. Dashed outlines mark cell boundaries; boxed regions are shown enlarged on the right. Scale bars: 10 μm. (O) Quantification of mean cellular EEA1 fluorescence intensity in GFP-RAB5(S34N)-expressing WT and C9orf72 KO HeLa cells in (N). Each point represents one cell; n = 21 cells per condition, pooled from three independent experiments. (P) Immunoblot analysis of the sEV markers ALIX, TSG101, and CD9 in paired whole-cell lysates (WCLs) and sEV preparations from WT and C9orf72 KO HeLa cells with or without GFP-RAB5(S34N). β-actin in the WCLs serves as a loading control; the sEV panels were loaded on an equal-cell-number basis. (Q) Quantification of sEV-associated marker levels in(P), normalized to cellular β-actin and expressed as fold change relative to WT cells without RAB5(S34N) overexpression, which were set to 1. n = 3 independent experiments. (R) Immunoblot analysis of ALIX, TSG101, and CD9 in WCLs and sEV preparations isolated from conditioned medium of WT and C9orf72 KO cells with or without C9orf72(W33A) expression. β-actin was used as a loading control for the WCLs. (S) Quantification of sEV-associated marker levels in (R), normalized to β-actin in the corresponding WCLs and expressed as fold change relative to WT cells without C9orf72(W33A) expression, which were set to 1. n = 3 independent experiments. Data are presented as mean ± SD. Statistical significance was assessed by two-tailed unpaired Student’s t-test (E, K, M), one-way ANOVA with Tukey’s post-hoc test (F, G, H, I), or two-way ANOVA with Tukey’s multiple-comparisons test (O, Q, S). *P < 0.05; **P < 0.01; ***P < 0.001; ****P < 0.0001; ns, not significant.

The N-terminal longin domain of C9orf72 contributes to small-GTPase recognition(Su et al., 2021; Tang, Sheng, Xu, Yan, et al., 2020). Substitution of Trp33 with alanine (W33A) markedly reduced RAB5 recovery in anti-GFP-mediated pull-down assays, while SMCR8 association was retained (Fig. 6D, H; Supplementary Fig. S6C). These results support a role for Trp33 in RAB5 association and argue against loss of SMCR8 association as explanations for the reduced RAB5 signal.

We next examined whether the complex stimulates RAB5 GTP hydrolysis. Recombinant GST-tagged RAB5 variants (WT, Q79L, and S34N) were purified as described above (Supplementary Fig. S6B). In an *in vitro* assay, addition of the C9orf72-SMCR8 preparation increased phosphate release relative to RAB5-alone and complex-alone controls, supporting stimulation of RAB5 GTP hydrolysis (Fig. 6I). The preparation containing C9orf72(W33A) was less effective, consistent with its reduced RAB5 binding. Because SMCR8 copurified with C9orf72, these experiments assess activity associated with the C9orf72-SMCR8 preparation and do not assign catalytic activity to C9orf72 alone.

Given that C9orf72 serves as a putative GAP for RAB5, we hypothesized that levels of GTP-bound active RAB5 would be elevated in C9orf72 KO cells. EEA1, a canonical RAB5 effector, is selectively recruited to early endosomes by the GTP-bound form of RAB5. We therefore examined RAB5 association with EEA1. C9-KO cells showed increased RAB5-EEA1 colocalization (Fig. 6J, K) and greater recovery of EEA1 in RAB5 immunoprecipitates (Fig. 6L, M). Increased RAB5-EEA1 association was also observed in C9-KO BV2 cells (Supplementary Fig. S6D). These observations are consistent with increased RAB5 effector engagement in both cell types.

To assess the contribution of RAB5-dependent trafficking to the endosomal and secretory phenotypes, we expressed dominant-negative GFP-RAB5(S34N). Expression of this mutant reduced EEA1 fluorescence intensity in both genotypes, with no significant difference between WT and C9-KO cells following mutant expression (Fig. 6N, O). Similarly, RAB5(S34N) expression reduced the levels of the sEV-associated markers ALIX, TSG101, and CD9 in both WT and C9-KO preparations and attenuated the difference between genotypes (Fig. 6P, Q). Together, these findings implicate dysregulated RAB5-dependent trafficking in both the endosomal abnormalities and the increased sEV-associated output associated with C9orf72 deficiency.

Given the impaired RAB5 engagement and reduced stimulation of GTP hydrolysis associated with the W33A mutation, we next examined whether C9orf72(W33A) could correct the elevated sEV-associated output in C9-KO cells. Although expression of C9orf72(W33A)-GFP partially reduced the elevated levels of sEV-associated markers in C9-KO preparations, these levels remained above those observed in untreated WT cells (Fig. 6R, S). This incomplete phenotypic correction is consistent with the impaired biochemical properties of the W33A mutant and supports a potential contribution of efficient RAB5 engagement to the regulation of sEV output.

Together, the interaction assays, in vitro hydrolysis measurements, effector-association analyses, and cellular suppression experiments support a role for C9orf72-SMCR8-dependent regulation of RAB5 in endosomal homeostasis and sEV release. Loss of this regulation provides a mechanistic model for prolonged RAB5 signaling, delayed RAB5-to-RAB7 conversion, and altered MVB trafficking in C9orf72-deficient cells.

### C9orf72 deficiency alters the protein and microRNA profiles of microglial sEV preparations

Having established that C9orf72 loss increases the yield of microglial sEV preparations through a RAB5-dependent mechanism (Figs. 1-6), we next asked whether the molecular cargo of these preparations is also altered. Given the prominent role of microglia in neuroinflammation and the inflammatory phenotype associated with C9orf72 loss-of-function in vivo, we focused on inflammation-related protein and RNA species.

Quantitative proteomic profiling of sEV preparations from WT and C9-KO BV2 microglia identified a set of candidate differentially abundant proteins. Given the established involvement of C9orf72 in microglial immune regulation, we focused on immune-associated proteins to explore potential changes in the inflammatory molecular profile of sEV preparations. By integrating the proteomic data with immune-related annotations from ImmPort and Gene Ontology, we identified a subset of candidate proteins associated with immune functions. Subsequent functional annotation and pathway prioritization highlighted biological processes involving leukocyte and myeloid-cell activation, neutrophil degranulation, interleukin signaling, Toll-like receptor signaling, and MHC class I antigen processing and presentation (Fig. 7A).

**Figure 7.**
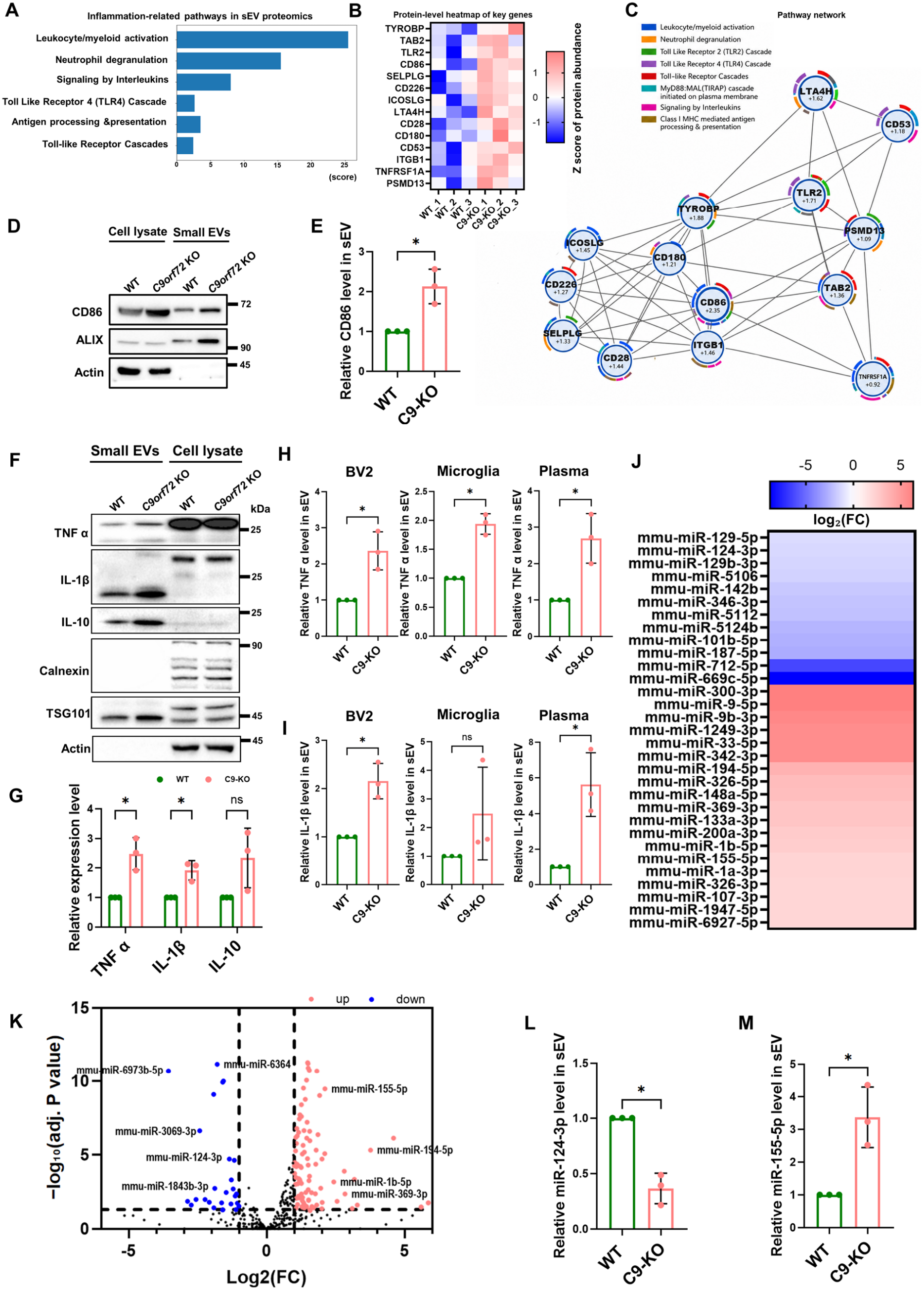
C9orf72 deficiency alters microglial sEV preparations toward a pro-inflammatory protein and miRNA profile. (A) Prioritized inflammation-related pathways identified from immune-associated differentially abundant proteins in C9-KO versus WT BV2-derived sEV proteomic datasets. (B) Heatmap of selected inflammation-associated proteins differentially abundant in WT and C9orf72 KO BV2-derived sEV preparations. Values represent row-wise Z-scores of normalized protein abundance (red, higher; blue, lower). Differences in abundance varied among individual proteins and biological replicates. CD86 (highlighted) was selected for independent immunoblot validation. n = 3 biological replicates per genotype. (C) Pathway-annotated protein-protein interaction network of selected differentially abundant proteins. Nodes represent proteins; gray edges indicate annotated protein-protein or shared-pathway associations. Colored node borders indicate pathway membership, color-coded as in the legend at upper left. Numerical labels indicate log₂ fold-change in C9orf72 KO versus WT sEV preparations. The network illustrates known functional associations among the selected candidates and does not imply experimentally verified protein interactions or pathway activation. (D) Immunoblot analysis of CD86 and ALIX in paired whole-cell lysates (WCLs) and sEV preparations from WT and C9orf72 KO BV2 cells. β-actin in the WCLs serves as a loading control; ALIX serves as an sEV-associated reference marker. The sEV lanes were loaded on an equal-cell-number basis. (E) Quantification of sEV-associated CD86 in (D), normalized to β-actin in the corresponding WCL and expressed as fold change relative to WT (set to 1). n = 3 independent experiments. (F) Immunoblot analysis of TNF-α, IL-1β, and IL-10 in paired sEV preparations and WCLs from WT and C9orf72 KO BV2 cells. Calnexin (an ER marker absent from bona fide sEVs) and TSG101 (an sEV-associated marker) are included as compositional controls; β-actin in the WCLs serves as a loading control. (G) Quantification of sEV-associated TNFα, IL-1β, and IL-10 levels in (F), normalized to β-actin in the corresponding WCLs and expressed as fold change relative to WT, which was set to 1. n = 3 independent experiments. (H, I) Relative levels of TNF-α (H) and IL-1β (I) in sEV preparations derived from WT and C9orf72-KO BV2 cells, primary mouse microglia, and mouse plasma, as determined by ELISA. Cytokine levels were normalized to the value of the corresponding WT group within each sample type. n = 3 independent experiments per group. (J) Heatmap of selected miRNAs differentially abundant between WT and C9orf72 KO BV2-derived sEV preparations by small-RNA sequencing. Colors represent log₂ fold-change in C9orf72 KO versus WT (red, increased; blue, decreased). (K) Volcano plot illustrating differences in relative miRNA abundance between C9orf72 KO and WT BV2-derived sEV preparations. The x-axis represents log₂ fold change, and the y-axis represents −log₁₀ (adjusted P values). Red and blue dots represent candidate miRNAs with increased and decreased relative abundance, respectively. (L, M) RT-qPCR quantification of miR-124-3p (L) and miR-155-5p (M) in sEV preparations derived from equivalent numbers of WT and C9orf72-KO BV2 cells. Relative miRNA abundance was calculated using the 2^−ΔCt method, with the corresponding WT sample set to 1 in each independent experiment. n = 3 independent experiments. Data are presented as mean ± SD. Statistical significance was assessed by two-tailed unpaired Student’s t-test (E, G, H, I, L, M). Differential abundance in proteomic (A-C) and small-RNA sequencing (J, K) datasets was assessed as described in Methods. *P < 0.05; ns, not significant.

Hierarchical clustering of selected immune-associated proteins revealed differences in their abundance profiles between WT and C9-KO sEV preparations (Fig. 7B). Notably, these candidates included the T-cell costimulatory molecule CD86. A pathway-annotated protein association network further illustrated the known functional relationships and shared biological pathways among these immune-associated candidates (Fig. 7C). Together, these exploratory analyses identified inflammation-associated molecular changes in C9orf72-deficient sEV preparations and provided a rationale for subsequent biochemical validation.

We validated key candidates by independent biochemical assays. Immunoblotting confirmed that CD86 was markedly more abundant in C9-KO sEV preparations than in WT preparations, with ALIX used as an sEV-associated reference (Fig. 7D, E). The pro-inflammatory cytokines TNF-α and IL-1β were likewise enriched in C9-KO preparations, whereas the anti-inflammatory cytokine IL-10 was not significantly changed (Fig. 7F, G). Calnexin was undetectable in the sEV preparations, consistent with absence of significant ER contamination. ELISA analysis confirmed significantly elevated TNF-α levels in C9-KO sEV preparations from BV2 cells, primary mouse microglia, and mouse plasma (Fig. 7H). IL-1β exhibited a similar pattern, although the increase did not reach statistical significance in primary microglia-derived sEV preparations (Fig. 7I). These findings support a broadly conserved pro-inflammatory shift in sEV-associated cytokine profiles across cellular and in vivo sources upon C9orf72 loss.

We next asked whether C9orf72 loss alters the sEV-associated miRNA profile. Exploratory small-RNA sequencing of WT and C9-KO BV2-derived sEV preparations identified candidate miRNAs with altered relative abundance (Fig. 7J, K). Among these, we focused on two miRNAs with well-established but opposing roles in the regulation of microglial inflammatory responses. The sequencing data indicated increased relative abundance of miR-155-5p, which promotes pro-inflammatory microglial activation(Butovsky et al., 2015; He et al., 2025), and decreased relative abundance of miR-124-3p(Kong et al., 2024; Ponomarev et al., 2011), which contributes to microglial quiescence and homeostatic identity. Subsequent RT-qPCR analysis of independent biological samples confirmed the direction of these changes (Fig. 7L, M).

Together, these findings indicate that C9orf72 deficiency not only increases sEV output but also alters the abundance of inflammation-associated proteins and miRNAs in microglial sEV preparations, as reflected by increased levels of CD86, TNF-α, IL-1β, and miR-155-5p, together with decreased miR-124-3p. These molecular alterations suggest a potential link between dysregulated sEV release and the chronic inflammatory phenotype associated with C9orf72 loss-of-function.

## Discussion

This study links C9orf72-SMCR8-dependent regulation of RAB5 to endosomal maturation and sEV release. Loss of C9orf72 or SMCR8 increased extracellular sEV-associated markers across multiple cell types. In C9orf72-deficient cells, CD63-positive compartments redistributed toward the cell periphery and underwent more frequent exocytic events. C9orf72 deficiency was also associated with increased RAB5 effector engagement, delayed RAB5-to-RAB7 conversion, prolonged retention of internalized EGF in early endosomal compartments, and reduced EGF and CD63 overlap with LAMP1. Together, these observations support a model in which impaired RAB5 regulation alters endosomal maturation and favors increased RAB27A-dependent sEV release.

The biochemical and cellular findings support this model. The C9orf72-SMCR8 complex associated with RAB5 and stimulated its GTP hydrolysis in vitro. The C9orf72 W33A substitution reduced RAB5 binding and apparent GAP activity, linking substrate engagement to the biochemical response. In cells, C9orf72 loss increased RAB5-EEA1 association, and dominant-negative RAB5 suppressed the elevated EEA1 fluorescence and sEV-associated marker output.

The incomplete phenotypic correction observed with C9orf72(W33A), together with its reduced RAB5 association and GTP hydrolysis-stimulating activity, supports a potential contribution of substrate engagement to the regulation of sEV output by the C9orf72-SMCR8 complex. These findings implicate RAB5 regulation. The cellular rescue experiments do not, however, distinguish the requirement for substrate engagement from that for catalytic stimulation. Manipulation of RAB7 nucleotide-state variants did not produce detectable differences in RAB5 or LAMP1 fluorescence intensity under the conditions tested.

Live-cell imaging further defines the maturation defect. RAB7 was recruited to endosomes in C9-KO cells, but RAB5 signal persisted after RAB7 arrival. The resulting compartments retained both early and late endosomal markers, indicating delayed resolution of RAB5-associated identity. Sustained RAB5 signaling could promote endosomal enlargement through prolonged effector recruitment and increased homotypic fusion, although the relative contributions of these processes were not determined. The enhanced abnormalities in C9-KO cells expressing RAB5(Q79L) are consistent with disrupted endosomal homeostasis under sustained RAB5 activation; they do not establish that all C9orf72-dependent effects occur through a single step in RAB5 nucleotide cycling.

The endosomal abnormalities were accompanied by changes in the positioning and exocytosis of CD63-positive compartments. RAB27A depletion and Nexinhib20 treatment suppressed the increase in sEV-associated markers, supporting dependence on exocytic machinery. Reduced CD63-LAMP1 overlap, together with increased peripheral CD63 distribution and exocytic-event frequency, is consistent with a shift in the balance between degradative and secretory trafficking. Direct measurements of MVB-lysosome fusion would be needed to establish the degradative branch of this model. The unchanged duration of CD63-pHluorin fluorescence events indicates that the clearest detected change was in event frequency; fluorescence-event duration does not directly resolve membrane-fusion kinetics.

This pathway may be particularly relevant to microglia. C9-KO BV2 cells showed increased extracellular particle yield, and microglial sEV preparations contained higher levels of TNF-α, IL-1β, CD86, and miR-155-5p. These changes could influence communication between microglia and neighboring neural cells and may interact with cell-autonomous defects in autophagy, lysosomal integrity, and innate immune regulation. Functional assays in recipient cells will be needed to establish the inflammatory activity of these preparations. The increased abundance of sEV-associated proteins in plasma additionally indicates an altered circulating pool, but does not distinguish increased release from reduced clearance or establish a microglial origin.

C9orf72-SMCR8 has been reported to regulate several small GTPases, including ARF1, RAB8A, and RAB11A(Li et al., 2026; Su et al., 2021; Tang, Sheng, Xu, Zhan, et al., 2020; Tang et al., 2023), and prior biochemical work has also reported activity toward RAB5A(Iyer et al., 2018; Shi et al., 2018). The present findings extend this work by linking RAB5 regulation to endosomal maturation and sEV-associated output. Regulation of multiple substrates could allow the complex to influence distinct trafficking processes. In this framework, RAB5 regulation would contribute to early endosomal maturation, whereas other substrates could affect lysosomal repair, recycling, or ciliogenesis. Further studies will be needed to define substrate selection in different membrane contexts and the contribution of WDR41-dependent targeting.

Several questions remain unresolved. The RAB5 suppression and C9orf72 rescue experiments support involvement of this pathway in sEV release but do not establish whether the altered inflammatory molecular profile is a direct consequence of RAB5-dependent trafficking. EEA1 association provides an indirect readout of RAB5 activity, and future studies could clarify how RAB5 nucleotide cycling relates to the observed trafficking phenotypes. C9orf72 also regulates other aspects of autophagy and lysosome biology that may contribute to these changes. Finally, complete C9orf72 knockout does not reproduce all consequences of the disease-associated repeat expansion; the relevance of this pathway to partial loss of C9orf72 in human disease remains to be established.

Together, our findings support a role for C9orf72-SMCR8-dependent RAB5 regulation in coordinating endosomal maturation and limiting sEV release. C9orf72 deficiency is associated with prolonged RAB5-positive endosomal identity, delayed cargo progression, and increased RAB27A-dependent sEV release. The accompanying changes in the immune-related molecular profile of microglial sEV preparations suggest a potential link between C9orf72 loss, endosomal dysfunction, and altered extracellular communication in ALS/FTD.

## Acknowledgements

This research was supported by The Xingdian Talents Support Program of Yunnan Province; Yunnan Fundamental Research Projects (202401BF070001-015); Funding for Undergraduate Innovation and Entrepreneurship Cultivation Program, School of Life Sciences, Yunnan University; Yunnan University Provincial-Level Undergraduate Innovation Training Program, (S202510673250); the Scientific Research Fund of the Yunnan Provincial Department of Education (2026J0032).

We are grateful to Dr. Nan Liu for providing the RAB5 and RAB7 expression plasmids. We also thank Dr. Qiuyuan Yin for generously sharing critical reagents for this study. We thank Meijiao Li and Xin Wang at the Electron Microscopy Center of Life Sciences, Yunnan University, for their technical assistance with TEM analysis. We additionally thank Drs. Xuna Wu and Shalan Li at the Mass Spectrometry Core Facility of Yunnan University for their expert technical support with mass spectrometry analysis.

## Author contributions

Qirui Zhao: Resources; Investigation; Formal analysis; Validation; Data curation; Methodology; Conceptualization; Writing—original draft. Shanshan Jiang: Investigation; Validation; Visualization. Zehui Li: Investigation. Yuqi Yin: Resources; Investigation. Mengdaijia Zhou: Validation; Investigation. Yuran Zeng: Investigation. Mei Yang: Conceptualization; Resources; Supervision; Funding acquisition; Visualization; Project administration; Writing—review and editing. Yonghua Wang: Conceptualization; Resources; Supervision; Project administration; Writing—review and editing.

## Materials and Methods

### Cell lines and cell culture

HeLa, HEK293 and A549 cells, together with their corresponding C9orf72-knockout (KO) and SMCR8 KO derivatives, were purchased from Ubigene (Guangzhou, China). BV2 C9orf72 KO, SMCR8 KO and SMCR8/C9orf72 double-knockout (dKO) cell lines were generated by CRISPR/Cas9-mediated genome editing as previously described(Li et al., 2026) . C9orf72 KO RAW264.7 cells were generated with the Cas9x3.0 knockout kit (Hycyte) using a single guide RNA (5′-GTATCATTCCCATGCTTACT-3′) targeting exon 4 of mouse *C9orf72*. Transfected cells were selected with puromycin (2 μg/mL), and loss of C9orf72 protein was verified by immunoblotting.

All cell lines were maintained in high-glucose Dulbecco’s Modified Eagle Medium (DMEM; #BCM005, Bio-Channel) supplemented with 10% fetal bovine serum (FBS; #FND500, ExCell Bio) and 1% penicillin-streptomycin (TransGen Biotech) at 37 °C in a humidified 5% CO₂ atmosphere. For experiments involving small extracellular vesicles (sEVs), FBS was first depleted of endogenous EVs by ultracentrifugation at 120,000 × *g* for 16 h; medium prepared with this serum is referred to hereafter as sEV-free complete medium.

### Animals

C9orf72 knockout mice (Jackson Laboratory, stock #027068) was maintained on a C57BL/6 J background as previously described(Li et al., 2026). All animal experiments were conducted in compliance with the ethical guidelines and approval from the Institutional Animal Care and Use Committee (IACUC) of Yunnan University (Protocol number: YNU20230547; YNU20261868).

### Primary microglia isolation

Primary microglia were isolated from postnatal mouse brains as previously described(Li et al., 2026). Pups were anaesthetised by hypothermia (30-50 s on ice), sterilised with 75% ethanol and rapidly decapitated, and the heads were rinsed in ice-cold PBS to remove blood. Brains were dissected in 2 mL ice-cold PBS; after removal of the olfactory bulbs and cerebellum, the remaining tissue was transferred to a chilled 6-well plate containing 0.5 mL ice-cold PBS and minced into 1-2 mm³ pieces with spring scissors. Digestion buffer (DMEM containing 8 U/mL papain and 125 U/mL DNase I; 0.5 mL per brain) was added, and the tissue was incubated at 37 °C for 20 min with gentle agitation every 5 min. Digestion was stopped with 3 mL pre-warmed complete medium (DMEM/F12, 10% FBS, 1% penicillin-streptomycin), and the tissue was triturated 10 times with a 1-mL pipette. After settling for 1 min, the supernatant was passed through a pre-wetted 70-μm cell strainer into a 50-mL tube; trituration and filtration were repeated until no visible clumps remained. Cells were pelleted at 200 × *g* for 10 min at room temperature, resuspended in complete medium supplemented with 2 ng/mL GM-CSF and plated on dishes pre-coated with 0.1 mg/mL poly-D-lysine. On the following day, non-adherent cells and debris were removed by washing with pre-warmed PBS, fresh GM-CSF-containing medium was added, and microglia were maintained for 4-7 days before use.

### Plasmids, siRNAs and transfection

pLenti-pHluorin_M153R-CD63-mScarlet was purchased from addgene (Addgene plasmid #172118). Mouse RAB5, RAB5(Q79L) and RAB5(S34N) cDNAs were subcloned into pGEX-6P-1 for bacterial expression.

Cells were seeded at 20,000 cells/cm² and transfected 24 h later with Lipofectamine 2000 (#11668027, Thermo Fisher Scientific) or Lipofectamine 8000 (#C0533, Beyotime) according to the manufacturers’ instructions. A 35-mm dish at ∼70% confluence received 1.5 μg plasmid DNA. For gene silencing, ON-TARGETplus siRNA pools targeting *RAB27A* or *C9orf72* (Hysigen) were transfected at 20 nM using Lipofectamine 8000, twice at a 24-h interval. Briefly, for one well of a 6-well plate, 3 μL Lipofectamine 8000 and 2.5 μL siRNA pool were each diluted in 100 μL Opti-MEM (#31985070, Gibco), incubated for 5 min, combined, incubated for a further 10 min and added dropwise to the cells. The transfection was repeated after 24 h, and conditioned medium was collected for sEV isolation 36 h after the second transfection. For larger culture formats, all components were scaled in proportion to the culture surface area

### Antibodies

Primary and secondary antibodies, together with the dilutions used for immunoblotting (IB) and immunofluorescence (IF), are listed in Tables 1 and 2.

**Table 1.** Primary antibodies.

| **Antigen** | **Catalog no.** | **Supplier** | **Application (dilution)** |
|---|---|---|---|
| ARL8A | 17060-1-AP | Proteintech | IF 1:200 |
| CD63 | ab8219 | Abcam | IF 1:200; IB 1:2000 |
| CD63 | sc-5275 | SANTA CRUZ | IF 1:200; IB 1:200 |
| CD63 | 556019 | BD Pharmingen | IB 1:2,000 |
| LAMP1 | ab25630 | Abcam | IF 1:200 |
| LAMP1 | ab24170 | Abcam | IF 1:200 |
| LAMP1 | 1D4B | DSHB | IF 1:50 |
| CD81 | A01281-2 | Boster | IB 1:2,000 |
| ALIX | PB0799 | Boster | IB 1:2,000 |
| RAB7 | # 9367 | Cell Signaling Technology | IB 1:1,000; IF 1:200 |
| HRS | A01174-1 | Boster | IB 1:1,000 |
| CD9 | BM4212 | Boster | IB 1:1,000 |
| TSG101 | BM4821 | Boster | IB 1:1,000 |
| β-Actin | BM0627 | Boster | IB 1:4,000 |
| GAPDH | A00227 | Boster | IB 1:3,000 |
| RAB5A | 46449 | Cell Signaling Technology | IB 1:1,000; co-IP 2 μL；IF 1:200 |
| RAB5 | A01891 | Boster | co-IP 2 μL |
| Calnexin | A03372-2 | Boster | IB 1:1,000 |
| EEA1 | 68065-1-Ig | Proteintech | IB 1:2,000；IF 1:200 |
| EEA1 | 3288 | Cell Signaling Technology | IF 1:200 |
| TNF-α | BA0131 | Boster | IB 1:2,000 |
| IL-1β | A00101 | Boster | IB 1:2,000 |
| IL-10 | A00021-2 | Boster | IB 1:2,000 |
| C9orf72 | GTX635397 | GeneTex | IB 1:1,000; IF 1:150; co-IP 2 μL |
| SMCR8 | GTX635798 | GeneTex | IB 1:1,000 |
| RAB27A | 17817-1-AP | Proteintech | IB 1:500 |
| CD86 | BM4121 | Boster | IB 1:1,000 |
| GFP | BM3883 | Boster | co-IP 2 μL |
| Cofilin | PB9620 | Boster | IB 1:1,000 |
| Vinculin | A01207 | Boster | IB 1:2,000 |
| Mouse IgG | ATXJ21021 | Abbkine | Co-IP 2 μL |
| Rabbit IgG | ATXK13021 | Abbkine | Co-IP 2 μL |

**Table 2.** Secondary antibodies.

| **Antibody** | **Catalog no.** | **Supplier** | **Application (dilution)** |
|---|---|---|---|
| HRP-conjugated anti-rabbit IgG | BA1061 | Boster | IB 1:7,000 |
| HRP-conjugated anti-mouse IgG | BA1062 | Boster | IB 1:7,000 |
| Alexa Fluor 488 anti-mouse IgG (H+L) | A-21202 | Invitrogen (Thermo Fisher Scientific) | IF 1:400 |
| Alexa Fluor 488 anti-rabbit IgG (H+L) | A-11008 | Invitrogen (Thermo Fisher Scientific) | IF 1:400 |
| FITC conjugated goat anti-rat IgG (H+L) | SA00003-11 | proteintech | IF 1:200 |
| Alexa Fluor 555 anti-mouse IgG (H+L) | A-31570 | Invitrogen (Thermo Fisher Scientific) | IF 1:400 |
| Alexa Fluor 555 anti-rabbit IgG (H+L) | A-31572 | Invitrogen (Thermo Fisher Scientific) | IF 1:400 |
| Alexa Fluor 647 anti-mouse IgG (H+L) | A-21235 | Invitrogen (Thermo Fisher Scientific) | IF 1:400 |
| Alexa Fluor 647 anti-rabbit IgG (H+L) | A-31573 | Invitrogen (Thermo Fisher Scientific) | IF 1:400 |
| Goat Anti-Mouse IgG Light chain specific | A25012 | Abbkine | IB 1:2,000 |
| Goat Anti-Mouse IgG heavy chain specific | A25112 | Abbkine | IB 1:2,000 |
| Mouse Anti-Rabbit IgG Light chain specific | A25022 | Abbkine | IB 1:2,000 |
| Goat Anti-Rabbit IgG heavy chain specific | A25222 | Abbkine | IB 1:2,000 |

### Immunoblotting

Cells seeded at 20,000 cells/cm² were washed with ice-cold PBS (#AR0032, Boster) and lysed for 25 min on ice in NP-40 lysis buffer (#AR0107, Boster) containing 1% protease inhibitor cocktail (#HY-K0010, MCE); sEV pellets were lysed in the same buffer. Proteins were resolved on 10% SDS-polyacrylamide gels and transferred to PVDF membranes (#1620113, Bio-Rad). Membranes were blocked for 1 h in 5% non-fat milk in Tris-buffered saline containing 0.01% Tween-20 (TBST; Biosharp), incubated overnight at 4 °C with primary antibodies diluted in 3% non-fat milk/TBST, washed three times (10 min each) in TBST and incubated for 1 h at room temperature with HRP-conjugated secondary antibodies in blocking buffer. After three further washes, signals were developed with SuperSignal ECL Chemiluminescent Substrate Detection Kit (AR1197, Boster) and captured on a ChemiDoc imaging system (#12003154, Bio-Rad). Band intensities were quantified in Fiji.

### Expression and purification of recombinant GST-RAB5 proteins

GST-RAB5, GST-RAB5(Q79L) and GST-RAB5(S34N) were expressed in *Escherichia coli* BL21(DE3) after induction with 0.3 mM IPTG at 17 °C overnight and purified with a GST-tag Protein Purification Kit (P2262, Beyotime). Bacteria were pelleted (4,000 × *g*, 20 min), resuspended in lysis buffer (4 mL per gram of wet pellet) containing 1 mg/mL lysozyme, incubated on ice for 30 min and lysed by sonication on ice (6 cycles of 10 s on/10 s off, 200-300 W). The lysate was cleared at 10,000 × *g* for 20 min at 4 °C, and ∼4 mL of supernatant was incubated with 1 mL equilibrated BeyoGold™ GST-tag Purification Resin for 60 min at 4 °C with gentle shaking. The slurry was transferred to an empty gravity column, washed five times with 0.5-1 mL lysis buffer, and bound protein was eluted in 6-10 fractions of 0.5 mL elution buffer. Fractions were collected separately and analysed by WB; peak fractions were pooled for downstream assays.

### Quantitative real-time PCR (qRT-PCR)

Total RNA was extracted with TRIzol reagent (Invitrogen) from sEV isolated from equal numbers of BV2 cells, and a fixed volume, representing a constant fraction of the RNA recovered from each sample, was used as the reverse-transcription input. Mmu-miR-124-3p and mmu-miR-155-5p were reverse transcribed in separate reactions using miRNA-specific stem-loop primers and the BeyoRT™ II First Strand cDNA Synthesis Kit (Beyotime, D7168). Subsequent qPCR was run on a Bio-Rad real-time PCR system with SYBR Green master mix (TransGen Biotech). Primer sequences are provided as below:

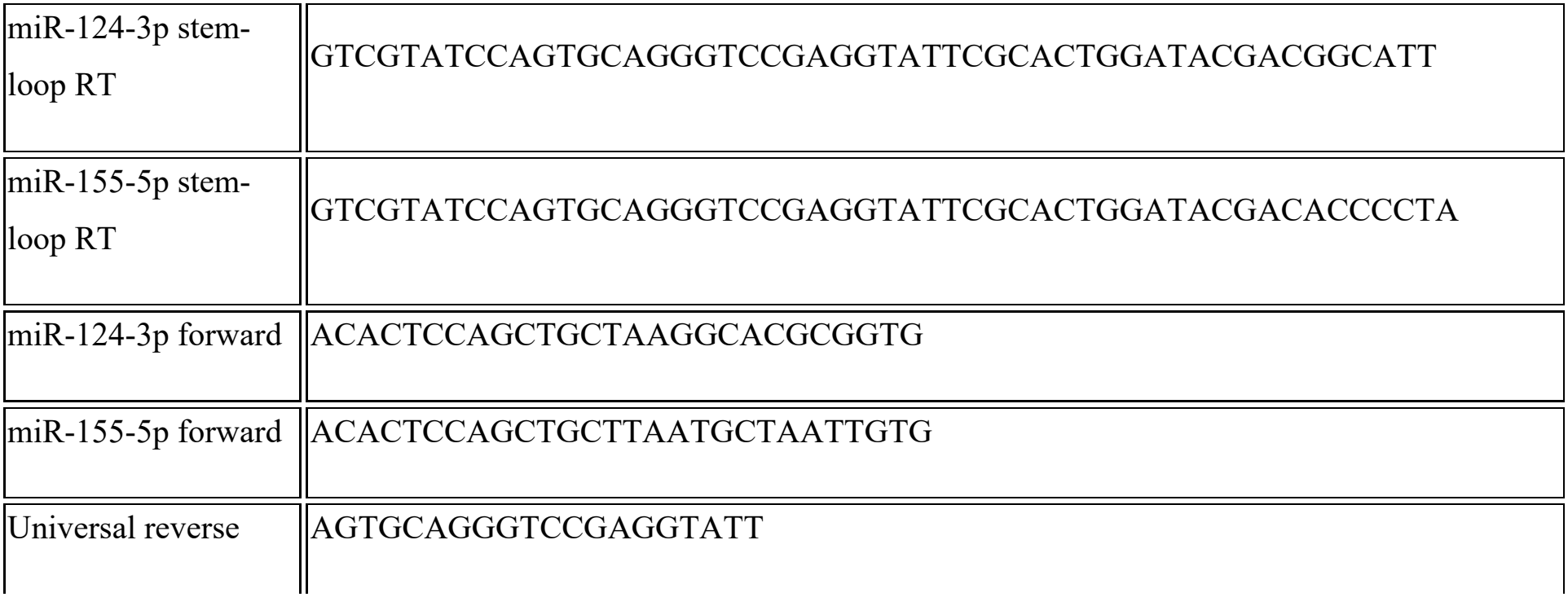

To standardize the input across samples, sEVs were isolated from conditioned media collected from equivalent numbers of donor cells. A fixed fraction of the total RNA recovered from each sEV preparation was used for reverse transcription. For each target miRNA, relative abundance was calculated using the 2^−ΔCt method, where ΔCt was defined as the difference between the Ct value of the C9orf72-KO sample and that of the corresponding WT sample. The WT value was set to 1 in each independent experiment. The resulting values represent relative miRNA recovery in sEV preparations standardized to donor cell number, rather than miRNA abundance per vesicle. All samples were assayed in technical triplicate alongside no-template and no-reverse-transcriptase controls.

### Co-immunoprecipitation and in vitro binding assays

For co-immunoprecipitation (co-IP) from cells, cells in 10-cm dishes were transfected and harvested 48 h later. Cells were lysed for 30 min on ice in co-IP buffer (50 mM Tris-HCl pH 7.4, 150 mM NaCl, 1 mM MgCl₂, 1% NP-40, supplemented with protease inhibitors). Cleared lysates were incubated with 2 μL of anti-C9orf72 or anti-RAB5 antibody for 2 h at 4 °C, followed by 30 μL of protein A/G agarose beads overnight at 4 °C with gentle rotation. Beads were washed three times with co-IP buffer, and bound proteins were eluted in 1× SDS-PAGE loading buffer and analysed by immunoblotting.

For in vitro binding assays, endogenous C9orf72 was immunoprecipitated from untransfected BV2 cell lysates using protein A/G beads coated with an anti-C9orf72 antibody. For assays involving C9orf72(W33A), HeLa cells at approximately 70% confluence were transfected with GFP-tagged wild-type C9orf72 or C9orf72(W33A) for 48 h, and the GFP-tagged proteins were immunoprecipitated using protein A/G beads coated with an anti-GFP antibody. In both cases, cell lysates were incubated with the corresponding antibody-coated beads for 4 h at 4 °C with rotation. Beads were washed twice with PBS and once with co-IP buffer (10 min each at 4 °C with rotation) and then incubated with purified recombinant GST-RAB5, GST-RAB5(Q79L), or GST-RAB5(S34N), as indicated, for 2 h at 4 °C with rotation. After three washes with co-IP buffer, bound proteins were eluted in 1× SDS-PAGE loading buffer and analysed by immunoblotting. Band intensities were quantified using Fiji.

### GAP activity assay

The ability of C9orf72-associated protein preparations to stimulate RAB5 GTP hydrolysis was assessed using a colorimetric GTPase Activity Assay Kit (Beyotime), which detects inorganic phosphate released during GTP hydrolysis through a chromogenic reaction measured at 630 nm. GFP-tagged C9orf72 and C9orf72(W33A) were immunoprecipitated from HeLa lysates with anti-C9orf72 antibody-coated protein A/G beads as above. Bead-bound C9orf72 variants, with or without purified RAB5 proteins, were transferred to a 96-well plate in assay buffer. Reactions were initiated by adding 5 μL of 200 μM GTP and incubated at 37 °C for 30 min with gentle mixing to avoid bubble formation. Chromogenic reagent (5 μL) was then added, plates were incubated at 37 °C for a further 20 min, and absorbance at 630 nm was recorded on a microplate reader. Inorganic phosphate concentrations were calculated from a phosphate standard curve generated under the same assay conditions and expressed in μM.

### Isolation of small extracellular vesicles

Cell-derived sEV: Cells were seeded at a density of 20,000 cells/cm² in 100 mm culture dishes and cultured until reaching 50% confluence. The culture medium was then replaced with sEV-depleted complete medium (10 mL per 100 mm dish) and incubated for 36 h. Conditioned medium was collected and subjected to sequential centrifugation for stepwise removal of contaminants: 300 × g for 10 min at 4 °C to discard intact cells and cell debris; 2,000 × g for 20 min at 4 °C to deplete apoptotic bodies; and 10,000 × g for 20 min at 4 °C to remove large extracellular vesicles.

Plasma-derived sEV: Blood was collected from mice into EDTA-coated tubes and centrifuged at 2,000 × g for 10 min at 4 °C. Plasma was diluted 10-fold in PBS and centrifuged at 10,000 × g for 20 min at 4 °C to remove large extracellular vesicles.

The resulting supernatant and diluted plasma were filtered through a 0.22 μm pore-size filter. sEV were pelleted from the filtrate by ultracentrifugation at 100,000 × g for 90 min at 4 °C using a P90at rotor in a CP90NX ultracentrifuge (Himac). The crude sEV pellet was resuspended in PBS and re-ultracentrifuged under identical conditions (100,000 × g, 90 min, 4 °C) to reduce residual contaminants. The final sEV pellet was resuspended in lysis buffer, PBS, or Tris buffer, depending on the downstream application, and stored at −80 °C until further use.

### Nanoparticle tracking analysis

sEV was prepared as described above, and particle concentration and size distribution were determined by nanoparticle tracking analysis (NTA) at Biomisp Co. Samples were stored at 4 °C without freezing and analysed on the day of collection to avoid particle damage. Three independent biological samples were analysed per condition, each was measured three times, and the mean was used. Camera settings and detection sensitivity were kept identical across all measurements.

### Elisa

The concentrations of TNF-α and IL-1β in sEV lysates were quantified using commercial sandwich ELISA kits (TNF-α: Boster, EK0527; IL-1β: Boster, EK0394) according to the manufacturer’s instructions. Briefly, isolated sEVs were lysed in 0.5% TritonX -100 lysis buffer containing protease inhibitors on ice. Lysates, standards and controls were added to pre-coated 96-well plates and incubated for 90 min at 37 °C. Biotinylated detection antibody was then added directly and incubated for 30 min at 37 °C. Plates were washed, and HRP-conjugated streptavidin was applied for 30 min. After wash, TMB substrate was used for color development, and the reaction was terminated with stop solution. Absorbance was measured at 450 nm using a microplate reader. Cytokine concentrations were calculated from the standard curve. All samples were assayed in duplicate. For comparisons between genotypes, cytokine concentrations were normalized to the corresponding WT value within each sample type and expressed as relative cytokine levels. The WT value was set to 1.

### Negative-stain transmission electron microscopy

sEVs were isolated from 30 mL of conditioned medium of BV2 cells (seeded at 20,000 cells/cm² in 100-mm dishes) as described above and concentrated to 0.1 mL in PBS by ultracentrifugation. Concentrated sEVs (3 μL) were adsorbed onto freshly glow-discharged carbon-coated grids for 5 min, washed twice with water (30 s each), negatively stained with 0.75% uranyl formate for 2 min, blotted with filter paper and air-dried. Images were captured using a HT7800 (Hitachi) operating at 80 kV.

### Immunofluorescence

Cells seeded at 20,000 cells/cm² on sterile glass coverslips were grown to ∼50% confluence, washed once with PBS and fixed in 4% paraformaldehyde (#30525-89-4, Thermo Fisher Scientific) for 20 min at room temperature. After three PBS washes, cells were simultaneously blocked and permeabilised for 1 h at room temperature in blocking buffer (1% BSA, 2% serum and 0.15% Triton X-100 in PBS), incubated overnight at 4 °C with primary antibodies diluted in 1% BSA/PBS (Table 1), washed three times with PBS (5 min each) and incubated with Alexa Fluor-conjugated secondary antibodies (Table 2) for 1 h at room temperature. All incubations were carried out in a humidified chamber. After three final PBS washes, coverslips were mounted in DAPI-containing mounting medium (MCE) and imaged after 12 h.

Images were acquired on an LSM980 confocal microscope (Carl Zeiss) with a 63×/1.40 NA Plan-Apochromat oil-immersion DIC M27 objective using ZEN software. Acquisition settings (laser power, gain and pinhole) were held constant for all images compared within an experiment.

Images were analysed in Fiji (https://fiji.sc): fluorescence intensity and puncta size were quantified with the Measure and Analyze Particles functions, and co-localisation was assessed using Manders’ correlation coefficients.

### Live-cell imaging and quantification of RAB5-to-RAB7 conversion

WT and C9orf72-KO HeLa cells were seeded in glass-bottom imaging dishes and co-transfected with plasmids encoding GFP-RAB5 and mCherry-RAB7. At 24 h post-transfection, live-cell imaging was performed using the confocal microscopy system described above, with cells maintained at 37 °C in an atmosphere of 5% CO₂. Time-lapse fluorescence images were acquired at 32-s intervals using identical acquisition settings for both genotypes. Fluorescence intensities of individual endosomes were quantified using the image analysis software described above.

The onset of RAB5-to-RAB7 conversion was defined as the first time point at which the mCherry-RAB7 fluorescence intensity on a GFP-RAB5-positive endosome exceeded the mean local background intensity by three standard deviations (SDs). The endpoint of conversion was defined as the time point at which GFP-RAB5 fluorescence intensity decreased to 25% of its peak value.

The conversion time was quantified as the number of frame intervals between these two time points, with each frame interval corresponding to 32 s.

### Quantification of peripheral distribution

For each cell, the total integrated fluorescence intensity (IFI) was measured over the entire cell area. The nuclear outline was traced on the DAPI channel and dilated isotropically by 5 μm (Dilate function) to define a perinuclear region of interest (ROI), within which IFI was measured. The peripheral fraction of the signal was calculated as [(total cellular IFI − perinuclear IFI)/total cellular IFI] × 100%.

### EGF uptake assay

HeLa cells were seeded at 20,000 cells/cm² on sterile coverslips in 24-well plates. After 24 h, the medium was replaced with fresh medium containing 100 ng/mL Alexa Fluor 488-conjugated EGF (EGF-AF488; #E13345, Thermo Fisher Scientific). Cells were incubated at 37 °C for 20 min, washed, and chased for 60 min in EGF-free medium. Cells were subsequently washed with PBS, fixed in 4% paraformaldehyde, and processed for fluorescence imaging as described above.

Intracellular EGF-AF488 fluorescence intensity and its colocalization with endosomal markers were quantified using Fiji.

### TIRF microscopy of MVE-plasma membrane fusion

To monitor fusion of multivesicular endosomes (MVEs) with the plasma membrane, HeLa cells were transfected with CD63-pHluorin and imaged by total internal reflection fluorescence (TIRF) microscopy; exposure of the lumenal pHluorin to the neutral pH of the medium upon fusion generates a transient burst of fluorescence. Imaging was performed on a Multi-SIM X(NanoInsight) microscope equipped with a stage-top incubator (37 °C, 5% CO₂), an Apo TIRF 100×/1.57 NA objective and a sCMOS camera. Time-lapse series were acquired at 2 Hz for 3 min.

### sEV proteomics and analysis

sEV pellets isolated from WT and C9-KO BV2 cell supernatants were lysed and subjected to standard in-solution tryptic digestion. Peptides were resuspended in resuspension buffer (0.2% v/v TFA, 5% v/v ACN) and analyzed by LC-MS/MS using a nanoflow Easy-nLC 1200 high-performance liquid chromatography system coupled to an Orbitrap Exploris 480 hybrid mass spectrometer (Thermo Fisher Scientific). Data acquisition was performed under standard data-dependent acquisition settings. Raw MS files were processed with MaxQuant software (v1.6.5.0) for protein identification and label-free quantification

Protein intensity values were log2-transformed for downstream statistical analysis. For each protein, differential abundance was calculated as log2FC = mean log2(*C9orf72* KO sEV intensity) − mean log2(WT sEV intensity), and statistical significance was evaluated using Welch’s t-test. Proteins with a fold change ≥ 1.5 or ≤ 1/1.5 and a nominal P value < 0.1 were retained as candidate differentially abundant proteins; this relatively lenient threshold was adopted for exploratory pathway enrichment analysis. To characterize immune-associated molecular changes, candidate proteins were intersected with immune-related gene sets from ImmPort and Gene Ontology immune system process annotations (GO:0002376 and its immune-related descendant terms). Proteins annotated in either resource were classified as immune-associated candidates.

These proteins were subsequently examined using GO Biological Process and Reactome annotations to identify their known biological functions and pathway associations. Immune-related pathways were prioritized using a custom combined score integrating net activation score, directional consistency, pathway relevance, and enrichment significance. This score was used as a descriptive ranking metric for exploratory pathway prioritization and was not interpreted as a statistical significance measure or a substitute for multiple-testing-adjusted enrichment P values.

Because immune-associated proteins were selected before pathway analysis, the resulting pathway annotations were interpreted as functional characterization of the selected candidates rather than evidence of unbiased enrichment of immune pathways across the entire proteome. For visualization, selected immune-associated proteins were displayed in a heatmap using row-wise Z-scores of normalized protein abundance. A pathway-annotated protein association network was constructed using annotated protein-protein interactions and shared pathway membership. Node border thickness represents the directional support score, while colored node borders indicate pathway membership. The network was used to visualize known functional relationships and prioritize candidates for experimental validation, rather than to infer experimentally demonstrated interactions or pathway activation. Candidate proteins included CD86, TYROBP, TLR2, TAB2, and TNFRSF1A.

### Small RNA sequencing and bioinformatic analysis

Small RNA sequencing was performed using RNA extracted from sEV preparations derived from WT and C9orf72-KO BV2 cells. RNA purity, concentration, and integrity were assessed using a NanoDrop spectrophotometer, a Qubit 3.0 fluorometer with the Qubit RNA HS Assay Kit, and an Agilent 4200 TapeStation system, respectively. Small RNA libraries were constructed by ligating adapters to the 3’and 5’ ends of small RNA molecules, followed by reverse transcription and PCR amplification. Library fragments of the desired size were purified by polyacrylamide gel electrophoresis. Library concentrations and fragment-size distributions were assessed using KAPA qPCR and the Agilent 4200 TapeStation system, respectively. Qualified libraries were pooled and sequenced on an Illumina sequencing platform. Raw sequencing reads were processed using fastp (v0.23.0) to remove adapter sequences, reads containing ambiguous nucleotides, and low-quality reads. Clean reads ranging from 18 to 35 nucleotides in length were retained and aligned to the reference genome using BWA (v0.7.13). Known miRNAs were identified by comparison with precursor and mature miRNA sequences in miRBase (v22), and novel miRNAs were predicted using miREvo (v1.2). Differential miRNA abundance was analysed using edgeR (version 3.20.9) following trimmed mean of M-values (TMM) normalization. P values were adjusted for multiple testing using the Benjamini–Hochberg method. Candidate differentially abundant miRNAs were screened using thresholds of |log₂ fold change| > 1 and adjusted P < 0.05. As small RNA sequencing was performed without independent biological replicates, the analysis was considered exploratory and used for candidate miRNA identification.

### Statistical analysis

Data are presented as mean ± SD. Comparisons between two groups were performed with unpaired two-tailed Student’s *t*-tests; comparisons among three or more groups were performed by one-way ANOVA and two-way ANOVA followed by multiple comparisons test. Analyses were carried out in GraphPad Prism 9. Significance is indicated as \**P* < 0.05, \*\**P* < 0.01, \*\*\**P* < 0.001 and \*\*\*\**P* < 0.0001.

