## supplement figures for "The C9orf72-SMCR8 complex acts as a RAB5 GAP to coordinate endosomal maturation and restrain small extracellular vesicle release"

1. Yunnan Key Laboratory of Cell Metabolism and Diseases, School of Life Sciences, Yunnan University, Kunming, China
2. Corresponding author. Mei Yang, E-mail: meiyang@ynu.edu.cn; Yonghua Wang (yonghuaw8002@ynu.edu.cn).

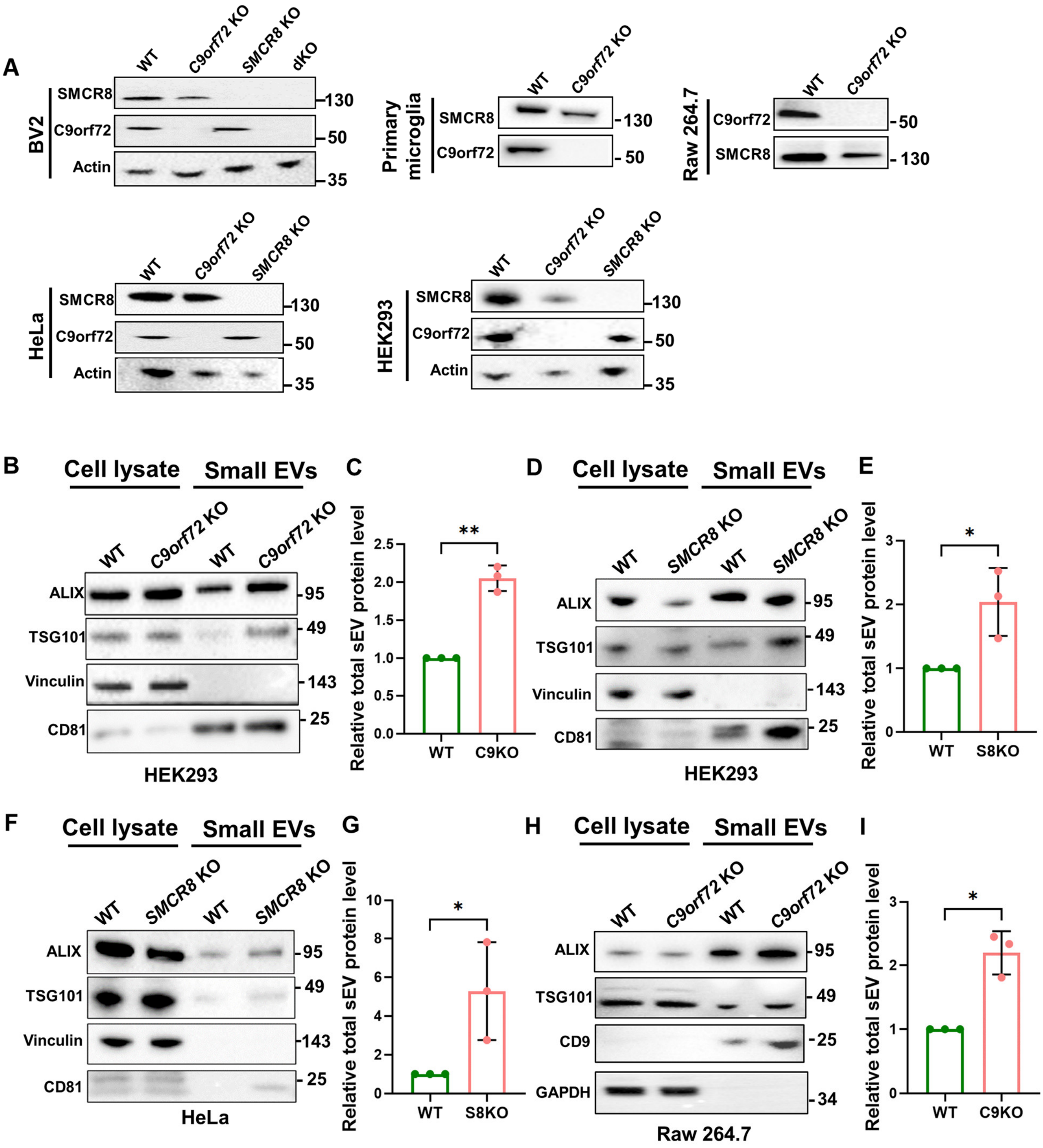

A
BV2
WT
C9orf72 KO
SMCR8 KO
dKO
SMCR8 130
C9orf72 50
Actin 35
Primary microglia
WT
C9orf72 KO
SMCR8 130
C9orf72 50
Raw 264.7
WT
C9orf72 KO
C9orf72 50
SMCR8 130
HeLa
WT
C9orf72 KO
SMCR8 KO
SMCR8 130
C9orf72 50
Actin 35
HEK293
WT
C9orf72 KO
SMCR8 KO
SMCR8 130
C9orf72 50
Actin 35
B
Cell lysate
Small EVs
WT
C9orf72 KO
WT
C9orf72 KO
ALIX 95
TSG101 49
Vinculin 143
CD81 25
HEK293
C
Relative total sEV protein level
2.5
2.0
1.5
1.0
0.5
0.0
**
WT
C9KO
D
Cell lysate
Small EVs
WT
SMCR8 KO
WT
SMCR8 KO
ALIX 95
TSG101 49
Vinculin 143
CD81 25
HEK293
E
Relative total sEV protein level
3
2
1
0
*
WT
S8KO
F
Cell lysate
Small EVs
WT
SMCR8 KO
WT
SMCR8 KO
ALIX 95
TSG101 49
Vinculin 143
CD81 25
HeLa
G
Relative total sEV protein level
10
8
6
4
2
0
*
WT
S8KO
H
Cell lysate
Small EVs
WT
C9orf72 KO
WT
C9orf72 KO
ALIX 95
TSG101 49
CD9 25
GAPDH 34
Raw 264.7
I
Relative total sEV protein level
3
2
1
0
*
WT
C9KO

**Supplementary Figure 1. Validation of C9orf72 and SMCR8 knockout cell lines and extension of sEV characterization to HEK293, HeLa, and RAW264.7 cells.**

(A) Immunoblot validation of C9orf72 and SMCR8 deficiency in WT, C9orf72-knockout (C9orf72 KO), SMCR8-knockout (SMCR8-KO), and C9orf72/SMCR8 double-knockout (dKO) BV2 cells; WT and C9orf72 KO primary microglia and RAW264.7 macrophages; and WT, C9orf72 KO, and SMCR8-KO HeLa and HEK293 cells. β-actin was used as a loading control where shown.

(B) Immunoblot analysis of ALIX, TSG101, and CD81 in whole-cell lysates (WCLs) and small extracellular vesicle (sEV) preparations isolated from conditioned medium of WT and C9orf72 KO HEK293 cells. Vinculin was used as a loading control for the WCLs.

(C) Quantification of sEV-associated marker levels in (B), normalized to vinculin in the corresponding WCLs and expressed as fold change relative to WT, which was set to 1. $n = 3$ independent experiments.

(D) Immunoblot analysis of ALIX, TSG101, and CD81 in WCLs and sEV preparations isolated from conditioned medium of WT and SMCR8-KO HEK293 cells. Vinculin was used as a loading control for the WCLs.

(E) Quantification of sEV-associated marker levels in (D), normalized to vinculin in the corresponding WCLs and expressed as fold change relative to WT, which was set to 1. $n = 3$ independent experiments.

(F)Immunoblot analysis of ALIX, TSG101, and CD81 in WCLs and sEV preparations isolated from conditioned medium of WT and SMCR8-KO HeLa cells. Vinculin was used as a loading control for the WCLs.

(G) Quantification of sEV-associated marker levels in (F), normalized to vinculin in the corresponding WCLs and expressed as fold change relative to WT, which was set to 1. $n = 3$ independent experiments.

(H) Immunoblot analysis of ALIX, TSG101, and CD9 in WCLs and sEV preparations isolated from conditioned medium of WT and C9orf72 KO RAW264.7 macrophages. GAPDH was used as a loading control for the WCLs.

(I)Quantification of sEV-associated marker levels in (H), normalized to GAPDH in the corresponding WCLs and expressed as fold change relative to WT, which was set to 1. $n = 3$ independent experiments.

Data are presented as mean ± SD. Statistical significance was assessed by two-tailed unpaired Student’s t-test (C, E, G, I). $*P < 0.05$, $**P < 0.01$.

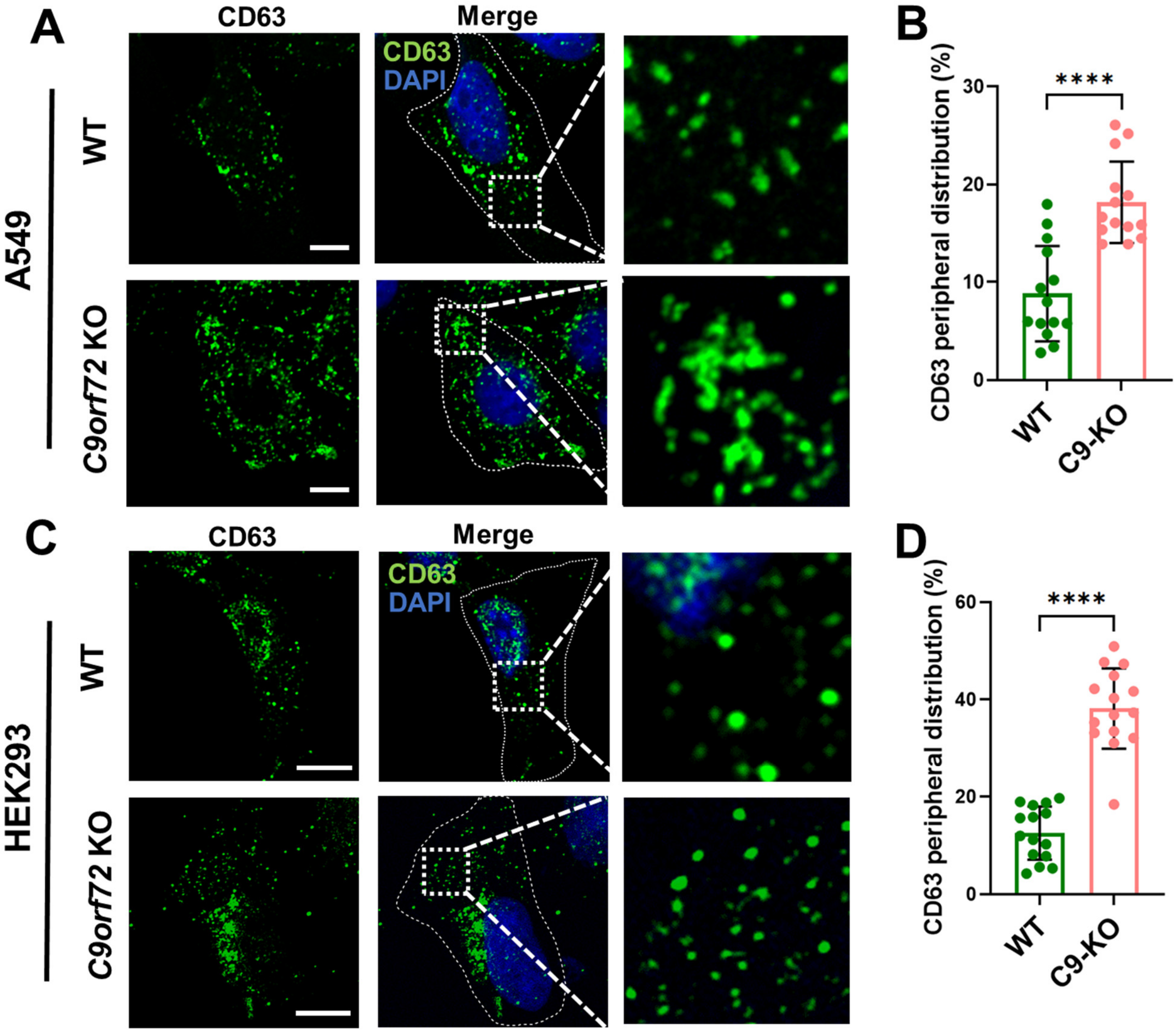

A
CD63
Merge
CD63
DAPI
A549
WT
C9orf72 KO
B
CD63 peripheral distribution (%)
30
20
10
0
****
WT
C9-KO
C
CD63
Merge
CD63
DAPI
HEK293
WT
C9orf72 KO
D
CD63 peripheral distribution (%)
60
40
20
0
****
WT
C9-KO

**Supplementary Figure 2. C9orf72 deficiency increases the peripheral distribution of CD63-positive compartments in A549 and HEK293 cells.**

(A) Representative immunofluorescence images of WT and C9orf72-knockout (C9orf72 KO) A549 cells stained for CD63 (green) and counterstained with DAPI (blue) to visualize nuclei. Dashed outlines indicate cell boundaries, and boxed regions are shown at higher magnification in the rightmost panels. Scale bars, 10 μm.

(B) Quantification of CD63 peripheral distribution in A549 cells from (A), expressed as a percentage. Each dot represents one cell; $n = 15$ cells per genotype from three independent experiments.

(C) Representative immunofluorescence images of WT and C9orf72 KO HEK293 cells stained for CD63 (green) and counterstained with DAPI (blue). Dashed outlines indicate cell boundaries, and boxed regions are shown at higher magnification in the rightmost panels. Scale bars, 10 μm.

(D) Quantification of CD63 peripheral distribution in HEK293 cells from(C), expressed as a percentage. Each dot represents one cell; $n = 15$ cells per genotype from three independent experiments.

Data are presented as mean ± SD. Statistical significance was assessed by two-tailed unpaired Student’s t-test (B, D). ****$P<0.0001$.

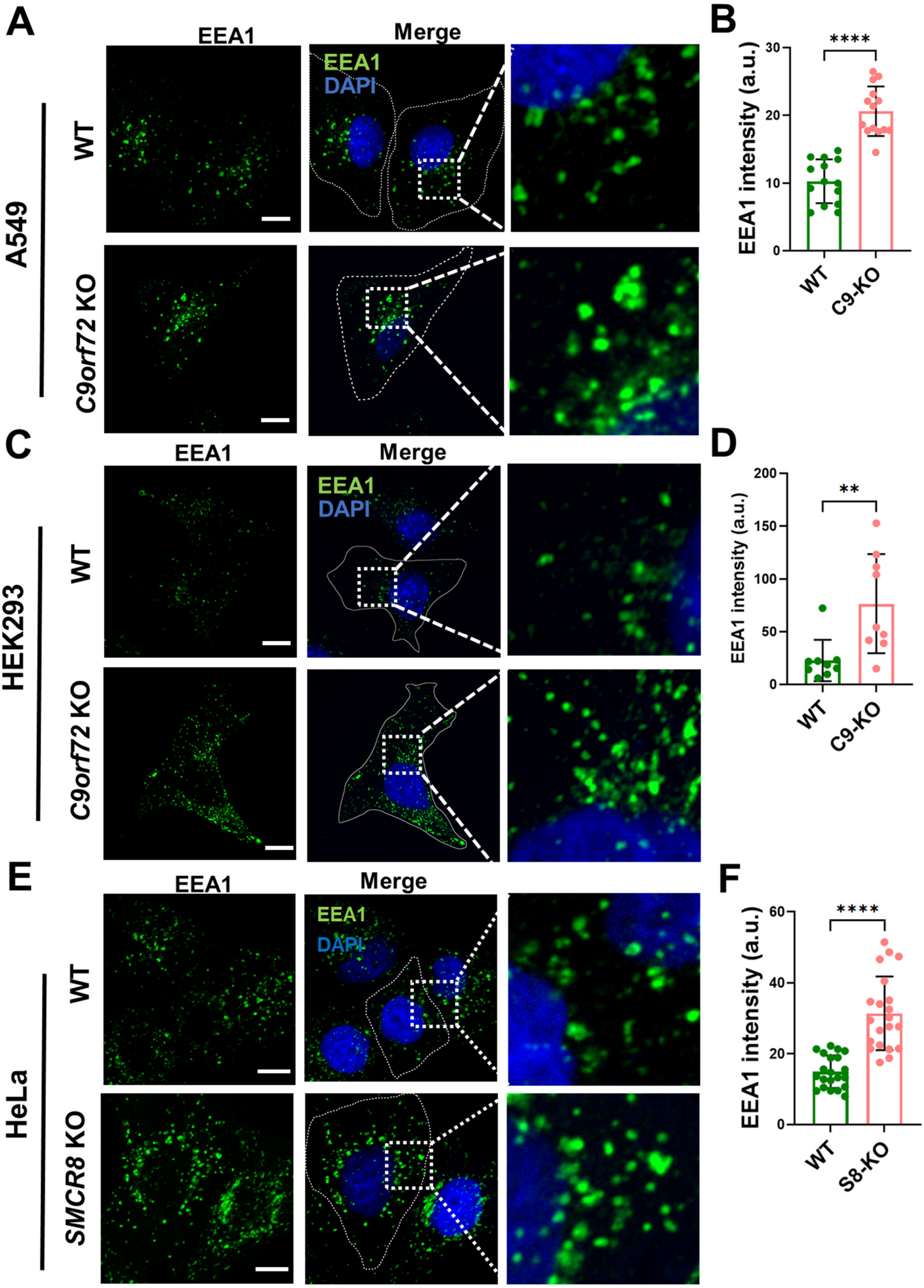

A
EEA1
Merge
EEA1
DAPI
A549
WT
C9orf72 KO
B
EEA1 intensity (a.u.)
30
20
10
0
****
WT
C9-KO
C
EEA1
Merge
EEA1
DAPI
HEK293
WT
C9orf72 KO
D
EEA1 intensity (a.u.)
200
150
100
50
0
**
WT
C9-KO
E
EEA1
Merge
EEA1
DAPI
HeLa
WT
SMCR8 KO
F
EEA1 intensity (a.u.)
60
40
20
0
****
WT
S8-KO

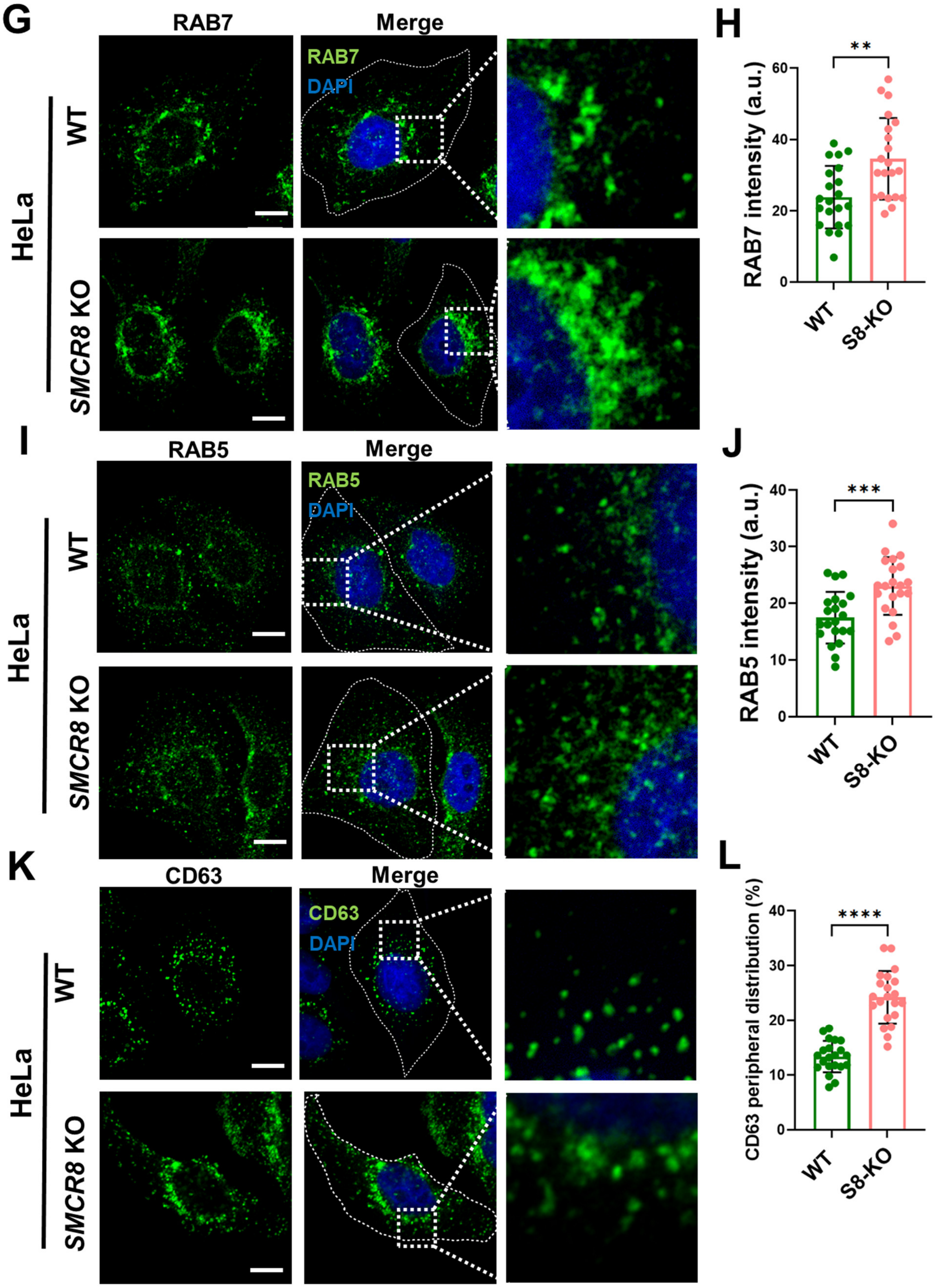

G
RAB7
Merge
RAB7
DAPI
HeLa
WT
*SMCR8* KO
H
**
RAB7 intensity (a.u.)
60
40
20
0
WT
S8-KO
I
RAB5
Merge
RAB5
DAPI
HeLa
WT
*SMCR8* KO
J
***
RAB5 intensity (a.u.)
40
30
20
10
0
WT
S8-KO
K
CD63
Merge
CD63
DAPI
HeLa
WT
*SMCR8* KO
L
****
CD63 peripheral distribution (%)
40
30
20
10
0
WT
S8-KO

**Supplementary Figure 3. C9orf72 or SMCR8 deficiency increases endosomal marker fluorescence, and SMCR8 deficiency promotes peripheral redistribution of CD63-positive compartments.**

(A)Representative immunofluorescence images of WT and C9orf72-knockout (C9orf72 KO) A549 cells stained for EEA1 (green). Nuclei were counterstained with DAPI (blue).

(B)Quantification of total EEA1 fluorescence intensity per cell in (A). n = 15 cells per genotype from three independent experiments.

(C)Representative immunofluorescence images of WT and C9orf72 KO HEK293 cells stained for EEA1 (green). Nuclei were counterstained with DAPI (blue).

(D) Quantification of total EEA1 fluorescence intensity per cell in (C). n = 9 cells per genotype from three independent experiments.

(E) Representative immunofluorescence images of WT and SMCR8-knockout (SMCR8-KO) HeLa cells stained for EEA1 (green). Nuclei are counterstained with DAPI (blue).

(F) Quantification of total EEA1 fluorescence intensity per cell in (E). n = 21 cells per genotype from three independent experiments.

(G) Representative immunofluorescence images of WT and SMCR8-KO HeLa cells stained for RAB7 (green). Nuclei were counterstained with DAPI (blue).

(H) Quantification of total RAB7 fluorescence intensity per cell in (G). n = 21 cells per genotype from three independent experiments.

(I) Representative immunofluorescence images of WT and SMCR8-KO HeLa cells stained for RAB5 (green). Nuclei were counterstained with DAPI (blue).

(J) Quantification of total RAB5 fluorescence intensity per cell in (I). n = 21 cells per genotype from three independent experiments.

(K) Representative immunofluorescence images of WT and SMCR8-KO HeLa cells stained for CD63 (green). Nuclei were counterstained with DAPI (blue).

(L)Quantification of CD63 peripheral distribution in (K), expressed as a percentage. n = 21 cells per genotype from three independent experiments.

For all representative images, dashed outlines indicate cell boundaries, and boxed regions are shown at higher magnification in the rightmost panels. Scale bars, 10 μm. Each dot represents one cell. Fluorescence intensity is expressed in arbitrary units (a.u.)

Data are presented as mean ± SD. Statistical significance was assessed by two-tailed unpaired Student’s t-test (B, D, F, H, J, L). $**P < 0.01$; $***P < 0.001$; $****P < 0.0001$.

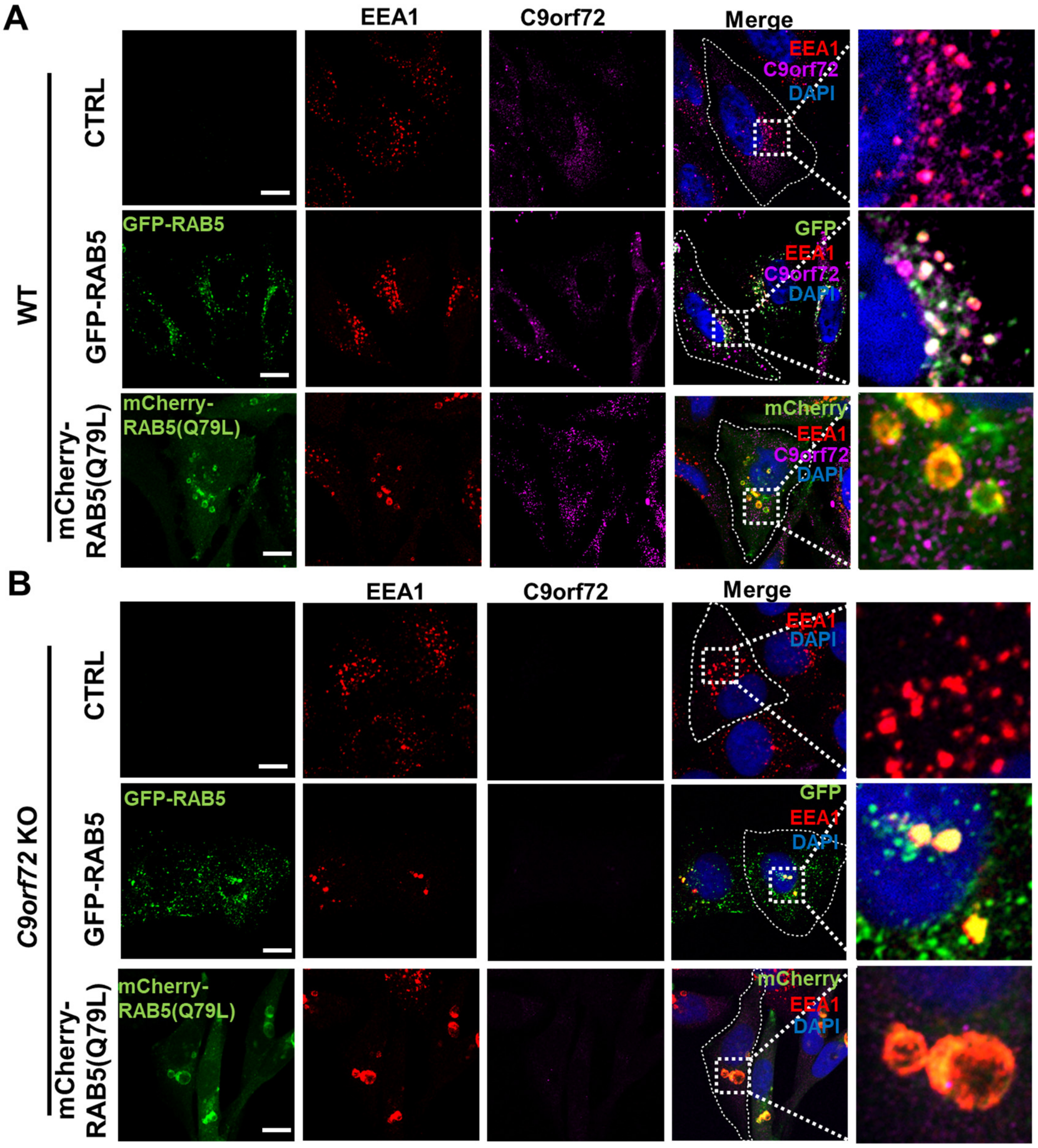

A
EEA1
C9orf72
Merge
WT
CTRL
EEA1
C9orf72
DAPI
GFP-RAB5
GFP-RAB5
GFP
EEA1
C9orf72
DAPI
mCherry-RAB5(Q79L)
mCherry-RAB5(Q79L)
mCherry
EEA1
C9orf72
DAPI
B
EEA1
C9orf72
Merge
*C9orf72* KO
CTRL
EEA1
DAPI
GFP-RAB5
GFP-RAB5
GFP
EEA1
DAPI
mCherry-RAB5(Q79L)
mCherry-RAB5(Q79L)
mCherry
EEA1
DAPI

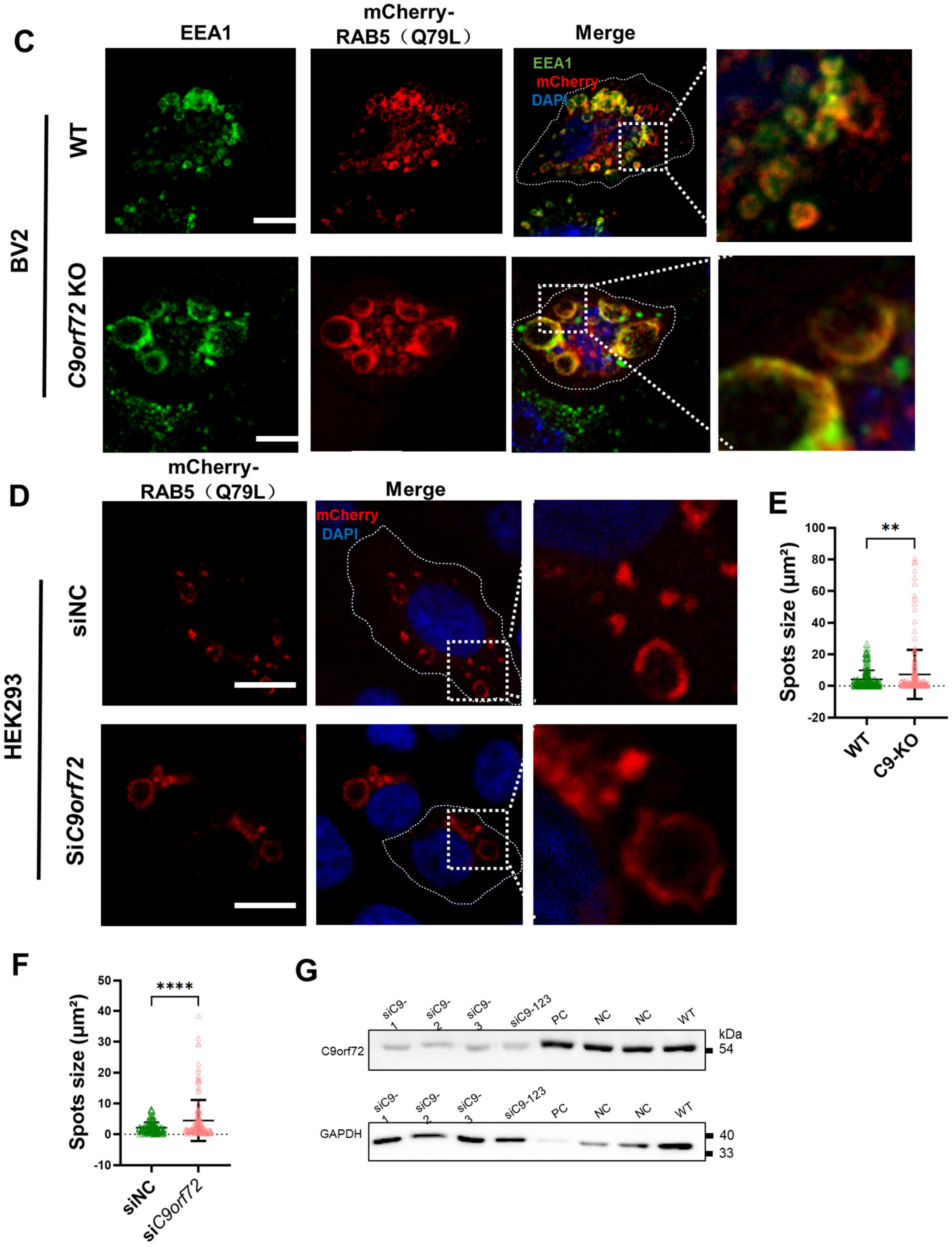


C
EEA1
mCherry-
RAB5（Q79L）
Merge
EEA1
mCherry
DAPI
BV2
WT
C9orf72 KO
D
mCherry-
RAB5（Q79L）
Merge
mCherry
DAPI
HEK293
siNC
SiC9orf72
E
Spots size (μm²)
100
80
60
40
20
0
-20
**
WT
C9-KO
F
Spots size (μm²)
50
40
30
20
10
0
-10
****
siNC
siC9orf72
G
siC9-1
siC9-2
siC9-3
siC9-123
PC
NC
NC
WT
C9orf72
kDa
54
siC9-1
siC9-2
siC9-3
siC9-123
PC
NC
NC
WT
GAPDH
40
33

### Supplementary Figure 4. C9orf72 deficiency enhances enlargement of RAB5(Q79L)-positive endosomes across multiple cell types.

(A，B) Representative confocal images of WT (A) and C9orf72-knockout (C9orf72 KO) (B) HeLa cells under control conditions (CTRL) or following transient expression of GFP-tagged wild-type RAB5 or mCherry-tagged constitutively active RAB5(Q79L). Cells were immunostained for EEA1 (red) and C9orf72 (magenta), and nuclei were counterstained with DAPI (blue). GFP-RAB5 and mCherry-RAB5(Q79L) signals are displayed in green for comparison. RAB5(Q79L) expression produces enlarged EEA1-positive endosomal structures, with C9orf72 signal associated with these structures in WT cells.

(C) Representative confocal images of WT and C9orf72 KO BV2 cells expressing mCherry-RAB5(Q79L) (red) and immunostained for EEA1 (green). Nuclei were counterstained with DAPI (blue).

(D) Representative confocal images of HEK293 cells transfected with non-targeting control siRNA (siNC) or C9orf72-targeting siRNA (siC9orf72) and expressing mCherry-RAB5(Q79L) (red). Nuclei were counterstained with DAPI (blue).

(E)Quantification of the projected area of individual RAB5(Q79L)-positive endosomal structures in(C). $n = 300$ structures per genotype sampled across three independent experiments.

(F)Quantification of the projected area of individual RAB5(Q79L)-positive endosomal structures in (D). $n = 300$ structures per genotype sampled across three independent experiments.

(G) Immunoblot validation of siRNA-mediated C9orf72 knockdown in HEK293 cells using three individual C9orf72-targeting siRNAs (siC9-1, siC9-2, and siC9-3) and their combination (siC9-123). GAPDH was used as a loading control.

Dashed outlines indicate cell boundaries, and boxed regions are shown at higher magnification in the rightmost panels. Scale bars, 10 μm. In (E) and (F), each point represents one endosomal structure; areas are expressed in $μm^2$.

Data are presented as mean ± SD. Statistical significance was assessed by two-tailed unpaired Student’s t-test (E, F). **$P < 0.01$; ****$P < 0.0001$.

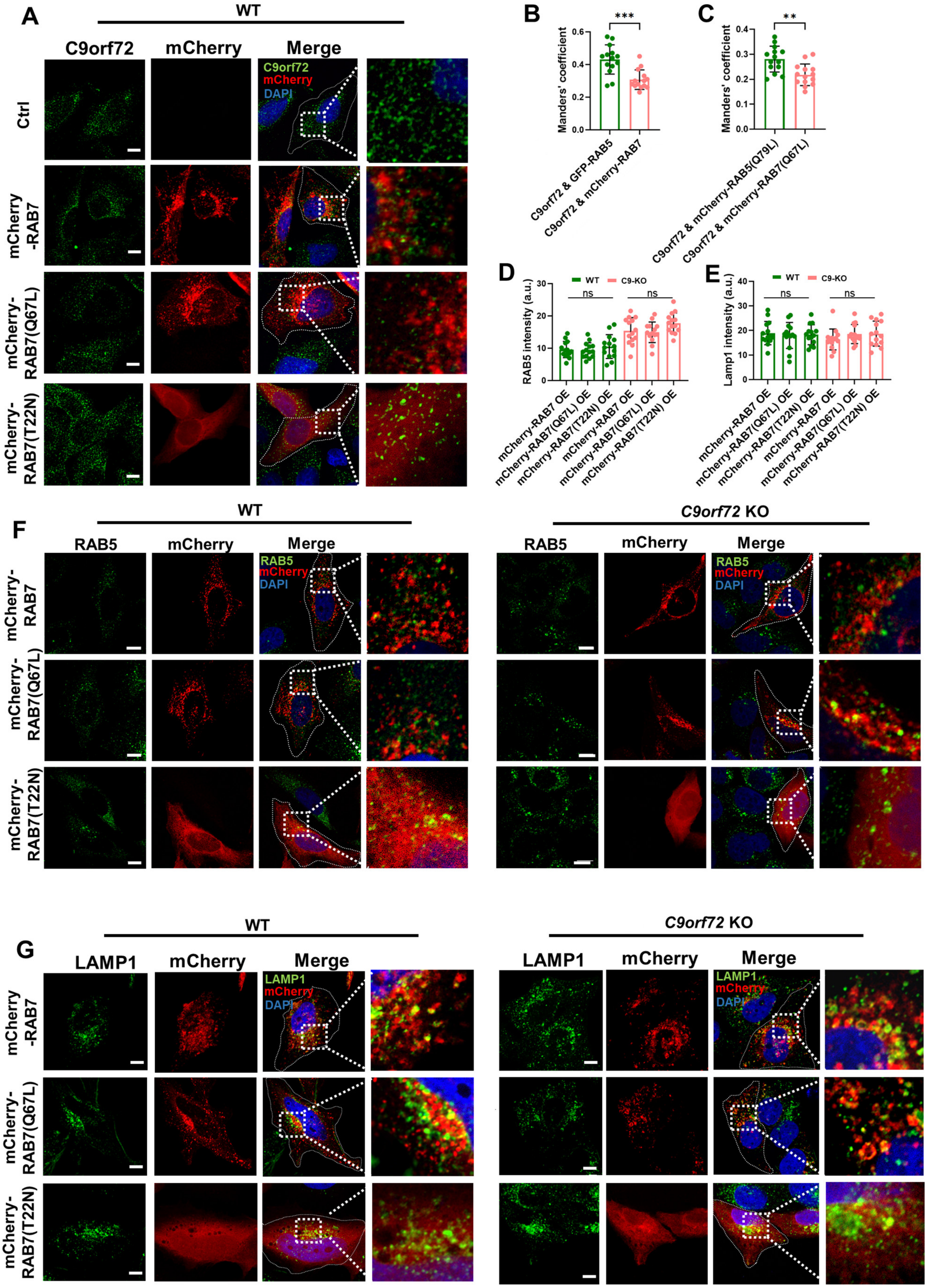

A
WT
C9orf72
mCherry
Merge
C9orf72
mCherry
DAPI
Ctrl
mCherry-RAB7
mCherry-RAB7(Q67L)
mCherry-RAB7(T22N)
B
***
Manders' coefficient
0.6
0.4
0.2
0.0
C9orf72 & GFP-RAB5
C9orf72 & mCherry-RAB7
C
**
Manders' coefficient
0.4
0.3
0.2
0.1
0.0
C9orf72 & mCherry-RAB5(Q79L)
C9orf72 & mCherry-RAB7(Q67L)
D
WT
C9-KO
ns
ns
RAB5 intensity (a.u.)
30
20
10
0
mCherry-RAB7 OE
mCherry-RAB7(Q67L) OE
mCherry-RAB7(T22N) OE
mCherry-RAB7 OE
mCherry-RAB7(Q67L) OE
mCherry-RAB7(T22N) OE
E
WT
C9-KO
ns
ns
Lamp1 intensity (a.u.)
40
30
20
10
0
mCherry-RAB7 OE
mCherry-RAB7(Q67L) OE
mCherry-RAB7(T22N) OE
mCherry-RAB7 OE
mCherry-RAB7(Q67L) OE
mCherry-RAB7(T22N) OE
F
WT
RAB5
mCherry
Merge
RAB5
mCherry
DAPI
C9orf72 KO
RAB5
mCherry
Merge
RAB5
mCherry
DAPI
mCherry-RAB7
mCherry-RAB7(Q67L)
mCherry-RAB7(T22N)
G
WT
LAMP1
mCherry
Merge
LAMP1
mCherry
DAPI
C9orf72 KO
LAMP1
mCherry
Merge
LAMP1
mCherry
DAPI
mCherry-RAB7
mCherry-RAB7(Q67L)
mCherry-RAB7(T22N)

**Supplementary Figure 5. Subcellular localization of wild-type and mutant RAB7 in WT and C9orf72-deficient HeLa cells.**

(A) Representative fluorescence images of WT HeLa cells under control conditions (Ctrl) or following transient expression of mCherry-tagged wild-type RAB7, constitutively active RAB7(Q67L), or dominant-negative RAB7(T22N) (red). Cells were immunostained for C9orf72 (green).

(B, C) Quantification of the colocalization of endogenous C9orf72 with WT RAB5 and WT RAB7 (B), or with the constitutively active mutants RAB5(Q79L) and RAB7(Q67L) (C), using Manders' colocalization coefficients. The RAB5 data were obtained from the corresponding images in Supplementary Fig. S4A.

(D, E) Quantification of mean cellular fluorescence intensities of RAB5 (D) and Lamp1 (E) in WT and C9orf72-knockout (C9-KO) HeLa cells transiently expressing mCherry-RAB7, mCherry-RAB7(Q67L), or mCherry-RAB7(T22N).

(F) Representative fluorescence images of WT and C9orf72-knockout (C9orf72 KO) HeLa cells transiently expressing mCherry-RAB7, mCherry-RAB7(Q67L), or mCherry-RAB7(T22N) (red) and immunostained for the early endosomal marker RAB5 (green).

(G) Representative fluorescence images of WT and C9orf72 KO HeLa cells transiently expressing the indicated mCherry-tagged RAB7 constructs (red) and immunostained for the late endosomal/lysosomal marker LAMP1 (green).

Nuclei were counterstained with DAPI (blue). Dashed outlines indicate cell boundaries, and boxed regions are shown at higher magnification in the rightmost panels. Scale bars, 10 μm. Data are presented as mean ± SD. Statistical significance was assessed by two-tailed unpaired Student’s t-test (B, C) and one-way ANOVA with Dunnett’s multiple-comparisons test (D, E). $**P < 0.01$; $***P < 0.001$; ns, not significant.

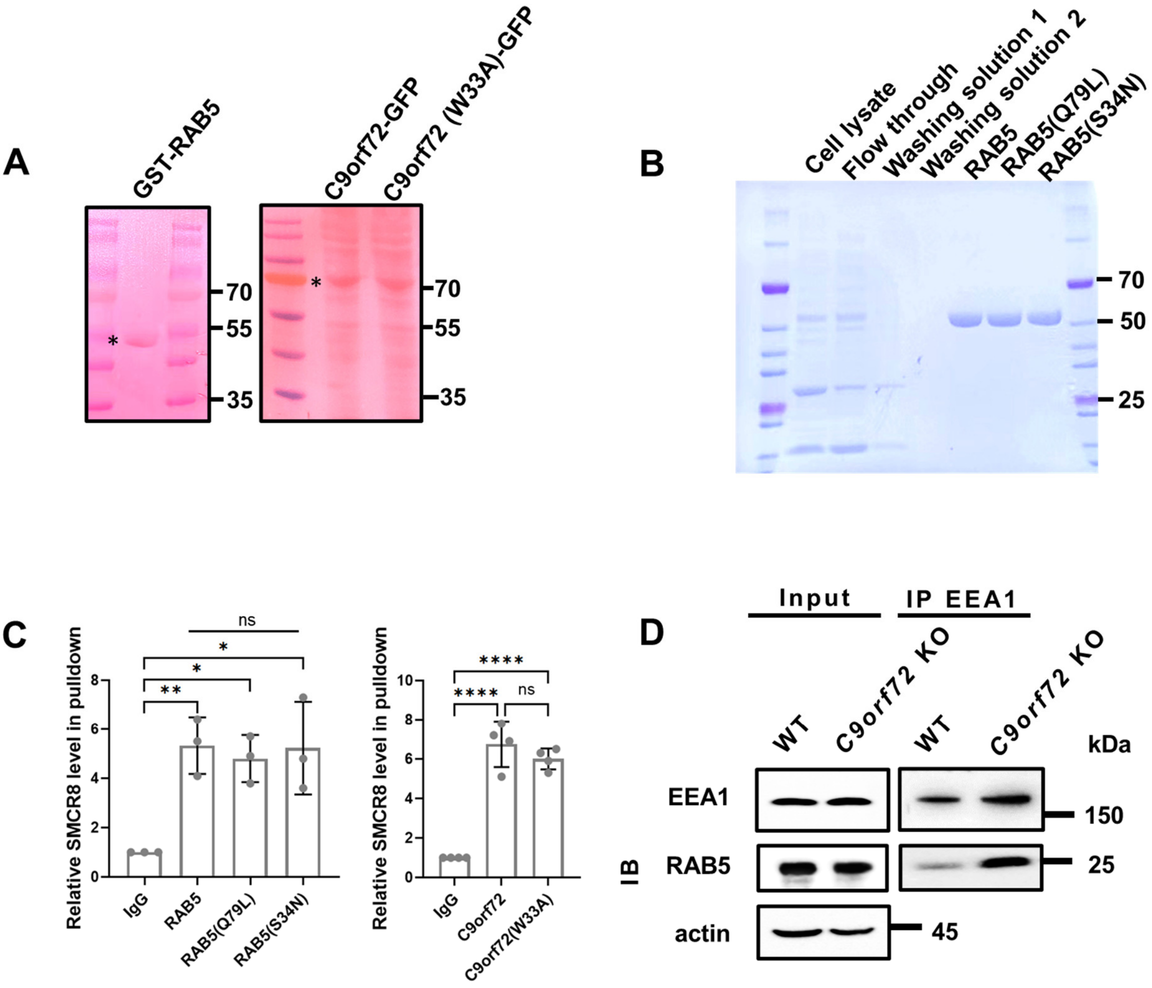

A
GST-RAB5
*
70
55
35
C9orf72-GFP
C9orf72 (W33A)-GFP
*
70
55
35
B
Cell lysate
Flow through
Washing solution 1
Washing solution 2
RAB5
RAB5(Q79L)
RAB5(S34N)
70
50
25
C
Relative SMCR8 level in pulldown
8
6
4
2
0
ns
*
*
**
IgG
RAB5
RAB5(Q79L)
RAB5(S34N)
Relative SMCR8 level in pulldown
10
8
6
4
2
0
****
****
ns
IgG
C9orf72
C9orf72(W33A)
D
Input
IP EEA1
WT
C9orf72 KO
WT
C9orf72 KO
kDa
IB
EEA1
150
RAB5
25
actin
45

### Supplementary Figure 6. Purification of recombinant RAB5 and C9orf72 proteins and analysis of RAB5-EEA1 association.

(A)Ponceau S-stained membranes showing recombinant GST-RAB5 and purified C9orf72-GFP, and the indicated C9orf72 mutant-GFP protein used in the in vitro GTPase activity assays. Asterisks indicate the expected migration positions of GST-RAB5 and C9orf72-GFP.

(B)Coomassie Blue-stained SDS-PAGE gel showing the purification of recombinant GST-tagged wild-type RAB5, constitutively active RAB5(Q79L), and dominant-negative RAB5(S34N) from Escherichia coli. Lanes contain cell lysate, flow-through, two wash fractions, and the purified GST-RAB5 proteins, as indicated.

(C)Left, Quantification of SMCR8 recovered in C9orf72 immunoprecipitates in (Figure 6C), normalized to the corresponding input SMCR8 levels and expressed relative to the IgG control. $n = 3$ independent experiments. Right, Quantification of SMCR8 recovered with WT C9orf72-GFP or C9orf72(W33A)-GFP in (Figure 6D), normalized to input SMCR8 and expressed relative to the IgG control. $n = 4$ independent experiments

(D) Co-immunoprecipitation analysis of RAB5-EEA1 association in WT and C9orf72-knockout (C9orf72 KO) BV2 cells. EEA1 immunoprecipitates (IP: EEA1) and input lysates were immunoblotted (IB) for EEA1 and RAB5. Actin was used as a loading control for the input lysates. Increased RAB5 recovery in EEA1 immunoprecipitates from C9orf72 KO cells is consistent with enhanced RAB5-EEA1 association.

Data are presented as mean ± SD. Statistical significance was assessed by one-way ANOVA with Dunnett’s multiple-comparisons test (C).*$P<0.05$; **$P < 0.01$; ****$P < 0.0001$.
